# Topological Data Analysis Reveals Functional Substructure in Disease Modules of the Human Interactome

**DOI:** 10.64898/2026.12.17.774879

**Authors:** Joseph Loscalzo, Luciana Garbayo, Vlad Elgart, Hao Xu, Rui-Sheng Wang, Constantino Tsallis, Giulia Menichetti

## Abstract

Disease modules, the subnetworks of the human protein–protein interactome associated with a disease, are commonly defined as the largest connected component (*LCC*) formed by disease-associated proteins. This locality-based definition is simple but presents each module as a single undifferentiated unit, and the fraction of disease proteins it retains depends on how seed proteins and interactions are assembled. We explored a complementary “glocal” (global plus local) representation based on topological data analysis (*TDA*) in which a Mapper construction partitions the module into overlapping clusters that are then summarized by persistent homology. We applied the approach to asthma, pulmonary arterial hypertension, chronic obstructive pulmonary disease, and coronary artery disease, using a conventional *LCC*-anchored construction and an *LCC*-independent construction on expanded disease-protein sets at three association-score cutoffs. Mapper resolved each module into 42 to 78 linked units of which 11 to 25% were enriched for coherent biological pathways, compared with 0.6 to 6.7% under size-matched or null-network controls. In the *LCC*-anchored construction, the topological scores of Mapper units were associated with drug-target content. In the expanded *LCC*-independent sets, persistent homology loop (*H_1_*) lifetimes followed a heavy-tailed *q*-exponential distribution that was heavier than in rewired or weight-permuted modules, and the longest-lived loops joined ligand–receptor and enzyme-family units to strongly interacting hub proteins. Other features, including the low *LCC* coverage of the conventional construction, depended on how modules were built. *TDA* may, therefore, complement proximity-based definitions of disease modules in uncovering disease mechanisms and therapeutic targets.

**Significance Statement:** Many diseases arise from perturbations that spread through networks of interacting proteins. Network medicine usually represents each disease as a single connected cluster of proteins, a definition that is simple but hides internal organization. We applied topological data analysis, a family of mathematical tools that describe the shape of data across scales, to four common diseases of the lungs and heart. The approach divides each disease cluster into smaller, overlapping units, a substantial fraction of which correspond to recognizable biological pathways, and identifies long-lived loops of interacting proteins that connect disease-specific signaling units to the network’s hub proteins. These results suggest a complementary and more finely resolved way to map disease biology and to prioritize candidate therapeutic targets.

## Introduction

Common diseases rarely result from a single molecular defect. They reflect combinations of genetic variants and environmental exposures acting through networks of interacting molecules within each individual’s genomic background (1, 2). Network medicine represents these perturbations as subgraphs of molecular interaction networks, of which the protein–protein interaction network (PPI, or interactome) is the one most directly tied to phenotype (3). Proteins associated with the same disease tend to lie in the same neighborhood of the interactome (2, 4, 5), and the resulting *disease module* has become a central organizing concept in the field. It has been used to relate diseases to one another (3), to interpret genetic association data, and to nominate drug targets and repurposing candidates (6).

In practice, the disease module is usually defined by locality. A common operational definition is the largest connected component (*LCC*) of the subgraph induced by disease-associated “seed” proteins, assessed against randomized seed sets of the same size and connectivity (degree) (3, 7). Many module-detection algorithms, including permutation-based (8, 9), seed-connector, and agglomerative (10, 11), and optimization-based methods, such as Steiner-tree and random-field Ising formulations (12–14), likewise restrict the module to proteins within one or two interactions of one another. This definition has two features that motivate the present work. First, a connected component reports no internal partition, so the *LCC* conveys little about which pathways or processes within a module are grouped together. Second, membership in the *LCC* depends on how seeds and interactions are assembled, and a substantial fraction of disease-associated proteins can fall outside it (3, 6); some of these may act through mechanisms, such as *trans*-acting expression or protein quantitative trait loci, that do not require direct physical interaction. A denser interactome might be expected to absorb such proteins, but across four interactome releases (2016–2024), we observed a trend toward lower, rather than higher, module-detection *z*-scores (*r* = −0.92, *P* = 0.08; *SI Appendix*, Fig. S1), consistent with a simple percolation argument (*SI Appendix*, Text S2).

Topological data analysis (*TDA*) offers a complementary description. Derived from algebraic topology, *TDA* characterizes the shape of data across scales (15). Persistent homology follows connected components (*H_0_*) and loops (*H_1_*) as a distance threshold is varied and records how long each feature persists (16), and the Mapper algorithm compresses a dataset into a graph of overlapping clusters (17). Mapper has, for example, identified a clinically distinct subgroup of breast cancers from gene-expression data (18). Because these tools treat disconnected components as legitimate features and can relate objects that are not directly linked, they allow a *glocal* (global plus local) view of a disease module that incorporates both direct interactions and more distant relationships.

Here, we apply *TDA* to the disease modules of asthma, pulmonary arterial hypertension (PAH), chronic obstructive pulmonary disease (COPD), and coronary artery disease (CAD). Because the conclusions of any module analysis may depend on how the module is built, we used two constructions: a conventional, locality-first construction anchored to the *LCC* of curated high-confidence seed sets (*HLA* sets), and a construction based on expanded disease-protein sets at three cutoffs of the gene–disease association score with no anchoring to the *LCC* (*ELI* sets). We asked three questions. Does Mapper resolve disease modules into functionally coherent units beyond what is expected by chance? Is topological organization related to independent drug-target evidence? And do persistence lifetimes in disease modules depart from exponential (Boltzmann–Gibbs) statistics in a way that the nonadditive formalism of *q*-entropy statistics (19, 20) can describe, and, if so, how does such a statistical mechanical approach inform disease determinants?

## Results

### Conventional, *LCC*-Based Modules Depend on How the Module Is Built

For the conventional analysis, curated seed sets were mapped to a weighted comprehensive interactome (*cPPI*; 17,350 proteins) and the *LCC* was constructed explicitly from seeds in the 90^th^ percentile of the disease association score distribution, allowing two seeds to be joined either directly or through a single connector protein adjacent to at least two seeds (*Materials and Methods*). This is a deliberately permissive construction. Of 5,862 disease proteins across the four diseases, 2,175 lay in the *LCC*s and 3,687 (62.9%) were excluded; per disease, 56.2 to 66.8% of disease proteins lay outside the module (Table 1 and Fig. 1). The greedy topological module search retained one connector per disease; thus, the selected module was essentially the seed *LCC* itself (Table 1).

**Fig. 1.**
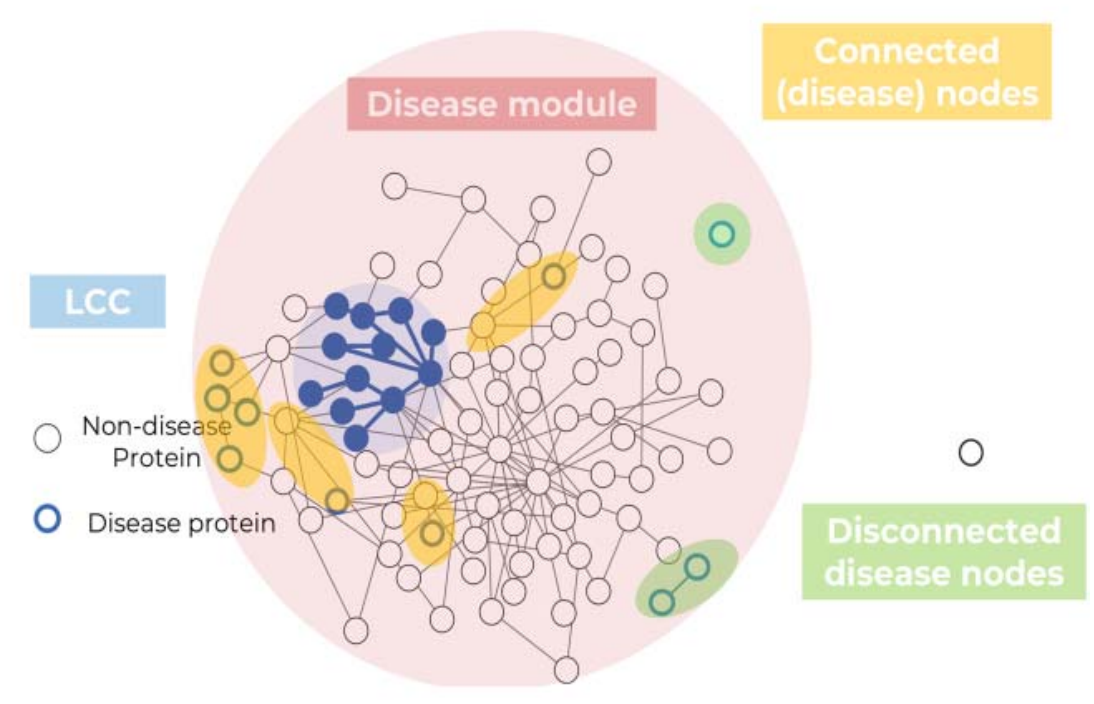
Architecture of a disease module derived from an highly curated *LCC*-anchored (*HLA)* analysis within the comprehensive interactome (*cPPI*). Solid blue nodes, *LCC* seed proteins; open blue circles, additional seed proteins; open circles, non-disease proteins. The pale pink field delimits the disease module, with connected (gold) and disconnected (bridged) (green) non-*LCC* nodes indicated. The proximity-based constraint retains only the *LCC*.

**Table 1.** Construction of the *LCC*-anchored (*HLA*) disease modules.

| **Disease** | **Disease proteins** | ***LCC* seeds** | **Connectors offered** | **Hybrid graph** | **Module *M*** | ***M*/seeds** | **Drug targets in *cPPI*** | **Disease proteins excluded from *M*, %** |
|---|---|---|---|---|---|---|---|---|
| Asthma | 2,366 | 785 | 16,130 | 16,915 | 786 | 100.1% | 67 | 66.8 |
| PAH | 741 | 287 | 16,260 | 16,547 | 288 | 100.3% | 104 | 61.1 |
| COPD | 806 | 352 | 16,273 | 16,625 | 353 | 100.3% | 26 | 56.2 |
| CAD | 1,949 | 751 | 16,171 | 16,922 | 752 | 100.1% | 64 | 61.3 |

*LCC* seeds are the rows of the disease seed matrix carrying at least one interaction; because that matrix is built from interacting proteins, every seed is present in the interactome and no seed is lost at this step. The greedy search was offered the connectors shown and retained one connector per disease, so the selected module is essentially the seed set itself. All parsed drug targets were present in the *cPPI*.

This low coverage, however, proved to depend on the construction. In the *ELI* set analysis of expanded disease-protein sets, with interactions taken directly from the *cPPI*, the seed *LCC* contained 72.1 to 88.8% of seeds at the 90th percentile of the association score, 86.6 to 90.2% at the 75th percentile, and 93.0 to 95.0% at the median, in each case well above degree-matched random sets (*z* = 4.6 to 10.0; empirical *P* = 0.005, the smallest attainable with 200 draws) (Table 2). After one-connector bridging, the *LCC* contained 99.5 to 99.9% of seeds at every cutoff. The low coverage of the conventional *LCC* analysis, therefore, appears to reflect how its seed–seed edges were obtained, from a precompiled disease adjacency matrix, more than an intrinsic lack of locality among disease proteins. In both constructions, disease proteins were more connected to one another than degree-matched random proteins, which is the property on which the *LCC* itself relies.

**Table 2.** *ELI*-based analysis at three cutoffs of the disease-protein association-score distribution.

| **Cutoff/disease** | **Seeds** | **Seed LCC, % (z)** | **Module (connectors)** | **Largest node, %** | **Distal seeds** | **Hop-matched excess (p)** | **DT recall** | **Enriched nodes, %** | **β\*** | **H<sub>0</sub> q** | **H<sub>1</sub> q** |
|---|---|---|---|---|---|---|---|---|---|---|---|
| **90th percentile** |  |  |  |  |  |  |  |  |  |  |  |
| Asthma | 993 | 73.2 (4.6) | 1,481 (488) | 8.0 | 266 | +0.002 (0.91) | 0.69 | 17.7 | 1.013 | 2.59 | 1.45 |
| PAH | 572 | 88.8 (10.0) | 857 (285) | 8.1 | 64 | +0.139 (0.001) | 0.30 | 19.4 | 0.949 | 2.38 | 1.02 |
| COPD | 926 | 79.2 (6.9) | 1,386 (460) | 7.9 | 193 | +0.104 (0.005) | 0.85 | 12.1 | 1.013 | 2.46 | 1.33 |
| CAD | 881 | 72.1 (5.4) | 1,327 (446) | 8.5 | 246 | −0.006 (0.85) | 0.47 | 13.1 | 1.013 | 2.55 | 1.11 |
| **75th percentile** |  |  |  |  |  |  |  |  |  |  |  |
| Asthma | 2,217 | 89.8 (6.8) | 2,845 (628) | 8.1 | 226 | −0.002 (0.96) | 0.81 | 20.3 | 0.885 | 2.44 | 1.46 |
| PAH | 1,205 | 89.9 (8.7) | 1,653 (448) | 7.7 | 122 | +0.106 (0.058) | 0.42 | 16.7 | 0.885 | 2.42 | 1.02 |
| COPD | 2,134 | 90.2 (7.4) | 2,755 (621) | 7.3 | 209 | +0.023 (0.52) | 0.92 | 18.8 | 0.885 | 2.41 | 1.47 |
| CAD | 2,000 | 86.6 (6.0) | 2,656 (656) | 7.1 | 268 | +0.023 (0.42) | 0.73 | 21.4 | 0.885 | 2.47 | 1.24 |
| **Median** |  |  |  |  |  |  |  |  |  |  |  |
| Asthma | 3,883 | 93.9 (5.9) | 4,601 (718) | 7.7 | 237 | +0.003 (0.91) | 0.85 | 23.6 | 0.756 | 2.38 | 1.44 |
| PAH | 2,272 | 93.4 (8.0) | 2,824 (552) | 8.3 | 150 | +0.027 (0.27) | 0.52 | 15.9 | 0.756 | 2.42 | 1.36 |
| COPD | 4,216 | 95.0 (7.0) | 4,918 (702) | 7.5 | 209 | −0.019 (0.42) | 1.00 | 21.9 | 0.756 | 2.38 | 1.51 |
| CAD | 3,890 | 93.0 (6.7) | 4,659 (769) | 7.8 | 272 | +0.013 (0.63) | 0.81 | 25.4 | 1.269 | 2.42 | 1.51 |

Seed *LCC*, percentage of seeds in the largest connected component of the seed-induced *cPPI* subgraph (***z*** against 200 degree-matched random sets of the same size; empirical *P* = 0.005 throughout). Module, proteins in the *H<sub>0</sub>* merge-path module, with non-seed connectors in parentheses. Largest node, share of module proteins in the largest Mapper nerve node. Distal seeds, seeds outside the seed *LCC*. Hop-matched excess, proximate co-member share of distal seeds minus that of connectors at the same hop distance (two-sided permutation *P*, 2,000 permutations). *DT* recall, fraction of known drug targets in the module. Enriched nodes, percentage of tested nerve nodes enriched for at least one pathway (null nerves, 0.6 to 1.0%). *β*\*, mean-field inverse temperature at the heat-capacity maximum. *H<sub>0</sub> q*, unbounded Lomax tail index (*q* = 1 + 1/*c*) of *H<sub>0</sub>* bar lengths; every value exceeds the 95% range of all three null families. *H<sub>1</sub> q*□, bounded *q*-exponential index of *H<sub>1</sub>* bar lengths.

### Mapper Resolves Disease Modules into Functionally Coherent Units

Persistence diagrams, persistence landscapes, and Mapper ‘nerves’ for the four conventional modules are shown in Fig. 2. Each Mapper nerve node is a cluster of proteins, and nerve nodes are linked within the nerve when they share proteins. The nerve was built on essentially the same proteins as the *LCC*: 721 of 735 asthma nerve proteins, 249 of 257 PAH nerve proteins, and 690 of 706 CAD nerve proteins were *LCC*-derived. Whereas the *LCC* presents these proteins as one connected component, the nerve divided them into 42 to 77 linked nodes.

**Fig. 2.**
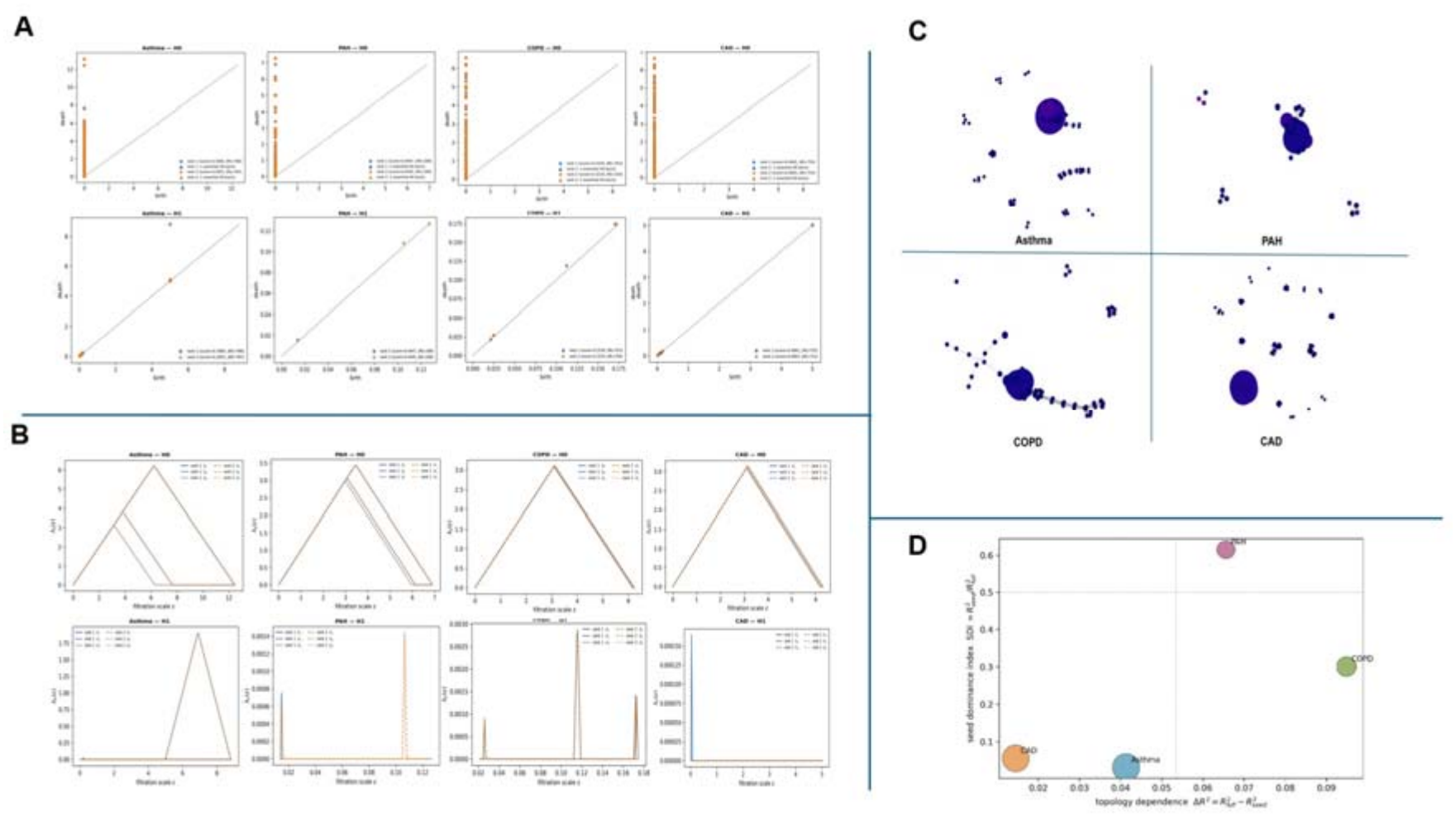
Persistence and Mapper representations of the conventional disease modules. (*A*) Persistence (birth–death) diagrams for the two highest-scoring candidate modules (blue, best; orange, second best). Points far from the diagonal are persistent features. (*B*) Persistence landscapes. The first three landscape functions (λ_1_, λ_2_, λ_3_) for the best (solid) and second-best (dashed) modules versus filtration scale ε; the standard deviation of λ_1_ is the landscape-deviation feature. (*C*) Mapper nerves (cluster graphs); node size is proportional to the number of assigned proteins. (*D*) Mapper-based disease architecture: seed dominance index (SDI, is the normalized log likelihood improvement score ranging from 0 to 1 with values near 1 indicating core-centricity and values near 0 indicating distributiveness) versus topology dependence (Δ*R*^2^, the incremental topology contribution, is the normalized log-likelihood score ranging from 0 to 1 with values near 1 indicating topological dependence and values near 0 indicating limited topology influence) for the four diseases.

A substantial fraction of these nodes was functionally coherent. Among nodes with at least three member proteins, 22.7% in asthma, 11.4% in PAH, and 24.1% in CAD were significantly enriched for Gene Ontology, Reactome, or KEGG pathways compared with size-matched random expectations of 6.7%, 2.6%, and 5.1%, respectively (Fig. 3*A*). Enriched nodes carried a median of 7 (asthma), 22 (PAH), and 9 (CAD) significant terms and recovered expected pathobiology; in asthma, for example, they included STAT-mediated receptor signaling, pattern-recognition-receptor cascades, and interleukin-family signaling. In this construction, enriched nodes tended to be smaller than unenriched nodes (medians 10 vs. 19 proteins in asthma, Mann–Whitney *P* = 0.019; 9 vs. 37 in PAH, *P* = 0.024; 19 vs. 56 in CAD, *P* = 0.064), although these tests are not independent because nerve nodes overlap (Fig. 3*B*).

**Fig. 3.**
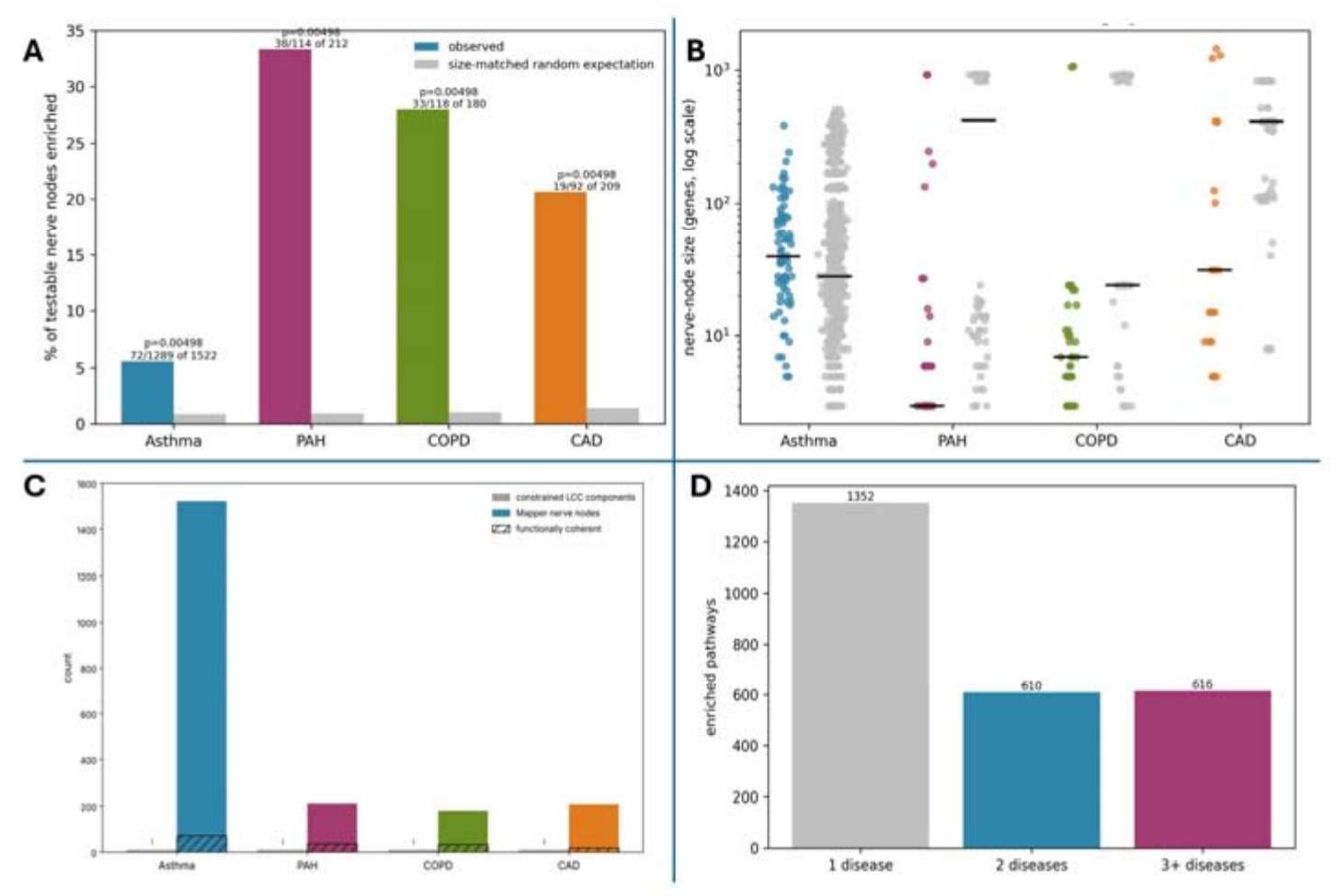
Mapper nerve nodes of the *HLA*-derived modules are functionally coherent. (*A*) Percentage of nerve nodes enriched for pathways versus size-matched random expectation. (*B*) Node size (log scale) for enriched versus unenriched nodes; enriched nodes are smaller in all three modules, nominally significant in asthma and PAH only. (*C*) The *LCC*-anchored disease module is a single connected component, whereas Mapper divides the same proteins into units (hatched, functionally coherent). The nerve protein universe is overwhelmingly *LCC*-derived, with few non-*LCC* connector proteins. (*D*) Pathway repertoires are largely disease-specific, with a small number of shared pathways.

One asthma node illustrates the kind of grouping that Mapper provides. It brings together arachidonic acid and leukotriene metabolism (ALOX5, CYSLTR1), adrenergic (ADORA1, ADORA2A, ADRB2) and muscarinic (CHRM4) signaling, and cyclic-nucleotide phosphodiesterases (PDE3A, PDE4C, PDE4D), components of a well-recognized axis governing bronchial smooth muscle tone. In the *LCC*, this axis appears only as an ADORA1/ADORA2A fragment. The grouping persisted after correction of the Mapper cover and after removal of label-derived information from the construction, but we regard it as an illustrative case rather than a systematic test.

Pathway repertoires were largely disease-specific (Fig. 3*D*). No enriched pathway recurred in three or more diseases, and seven were shared by two: six between asthma and PAH, which are redundant annotations of a single adaptive-immune and antigen-presentation protein block, and one between asthma and CAD. Mean pairwise Jaccard similarity of disease pathway repertoires was 0.006, with no evidence of more sharing than expected under label permutation (*P* = 1.0). Removing the seed proteins shared with three common disease endotypes (inflammation, thrombosis, and fibrosis) largely preserved Mapper topology relative to degree-matched random removal. In addition, drug targets tended to be enriched in endotype submodules (*SI log-scal*, Text S5 and Figs. S2–S4), consistent with the view that many drugs for common complex diseases act on mediators of shared responses rather than on primary disease drivers. Because endotype protein sets are large and span many pathways, resolving them may require analysis of their subdomains, as has been done for autoimmunity (21).

Functional coherence was also observed in the *ELI* construction. With a single Mapper setting fixed in advance on the 75th-percentile sets and applied unchanged to the other cutoffs, the nerve covered every module protein in 69 to 78 nodes, and no node held more than 8.5% of module proteins at any cutoff (*SI Appendix*, Fig. S9). Of the tested nodes, 12.1 to 19.4% were enriched at the 90th percentile, 16.7 to 21.4% at the 75th percentile, and 15.9 to 25.4% at the median, compared with 0.6 to 1.0% in null nerves (*P* = 0.005 in each case) (Table 2). In these larger modules, however, enriched nodes were larger, rather than smaller, than unenriched nodes (Mann–Whitney *P* ≤ 0.042 at every cutoff), suggesting that the association between node size and coherence noted above appears to be specific to the conventional construction.

Mapper is not the only way to partition a module. When we compared it with Leiden and Louvain community detection, spectral clustering, and fixed-radius neighborhoods on the same protein sets, at matched cluster-size distribution and coverage, Mapper’s fraction of enriched clusters was lower than that of every baseline in all four diseases (*SI Appendix*, Text S7 and Fig. S10). We, therefore, do not claim that Mapper is a superior community-detection method. Rather, its potential value lies in combining a functional partition with the persistence descriptors and drug-target analyses described below, within a single topological framework.

A partition can arise from the composition of a protein set or from the arrangement of interactions among its members. To separate these possibilities, we recomputed the construction on two families of null model: random protein sets matched on degree or weighted degree, which replace the proteins, and degree-preserving rewired or weight-permuted modules, which retain them and perturb the wiring (*SI Appendix*, Text S8, Tables S4 and S5). Seed sets localized as expected (*z* = 10.2 to 16.6 against degree-matched sets; empirical *P* = 0.002). Weighted modularity of the module was lower than in degree-preserving rewirings of itself (*z* = −4.3 to −12.4), whereas on the binary topology it was far higher (*z* = +11.1 to +41.3), indicating that interaction weights are arranged orthogonal to the topological community structure rather than reinforcing it. The Mapper nerve, computed on weighted distances, was nonetheless more modular than the nerves of those rewirings (*z* = +0.2 to +2.9) and of weight-permuted modules (+0.2 to +3.9).

### Topological Scores and Drug-Target Evidence

We next asked whether the topological organization of conventional modules was related to independent drug-target evidence, using the Open Targets disease-specific association score (*OTS*) as a reference. Drug targets are often, but not always, seed proteins, because many were identified by reductionist experiments without regard to network structure or by phenotypic screening (22). For each nerve node, we combined persistent-homology summaries (persistence entropy, bottleneck and Wasserstein magnitudes, and landscape deviation; *Materials and Methods*) into a *TDA* feature score (*TDA*F score). Nodes with *TDA*F scores above 0.5 were enriched for drug targets relative to those below 0.5 (χ^2^ = 9.31, *P* = 0.0023) (Fig. 4*A*). Among drug-target-containing nodes, the *TDA*F score was strongly correlated with *OTS* in asthma (*n* = 16; Pearson *r* = 0.916, Spearman ρ = 0.945) and less strongly in PAH (*n* = 30; *r* = 0.589, ρ = 0.357) (Fig. 4*B*). In a classification of drug-target status, the *TDA*-based approach had higher accuracy than an *LCC*-based comparator (0.685 vs. 0.492; *SI Appendix*, Table S1): Among 32 failed-trial targets curated from the literature for these four diseases, Mapper excluded 9 targets that the *LCC* retained, whereas the reverse occurred once (continuity-corrected McNemar χ^2^ = 4.800, *P* = 0.0269; *SI Appendix*, Table S2); the corresponding comparison for successful-trial targets was not significant.

**Fig. 4.**
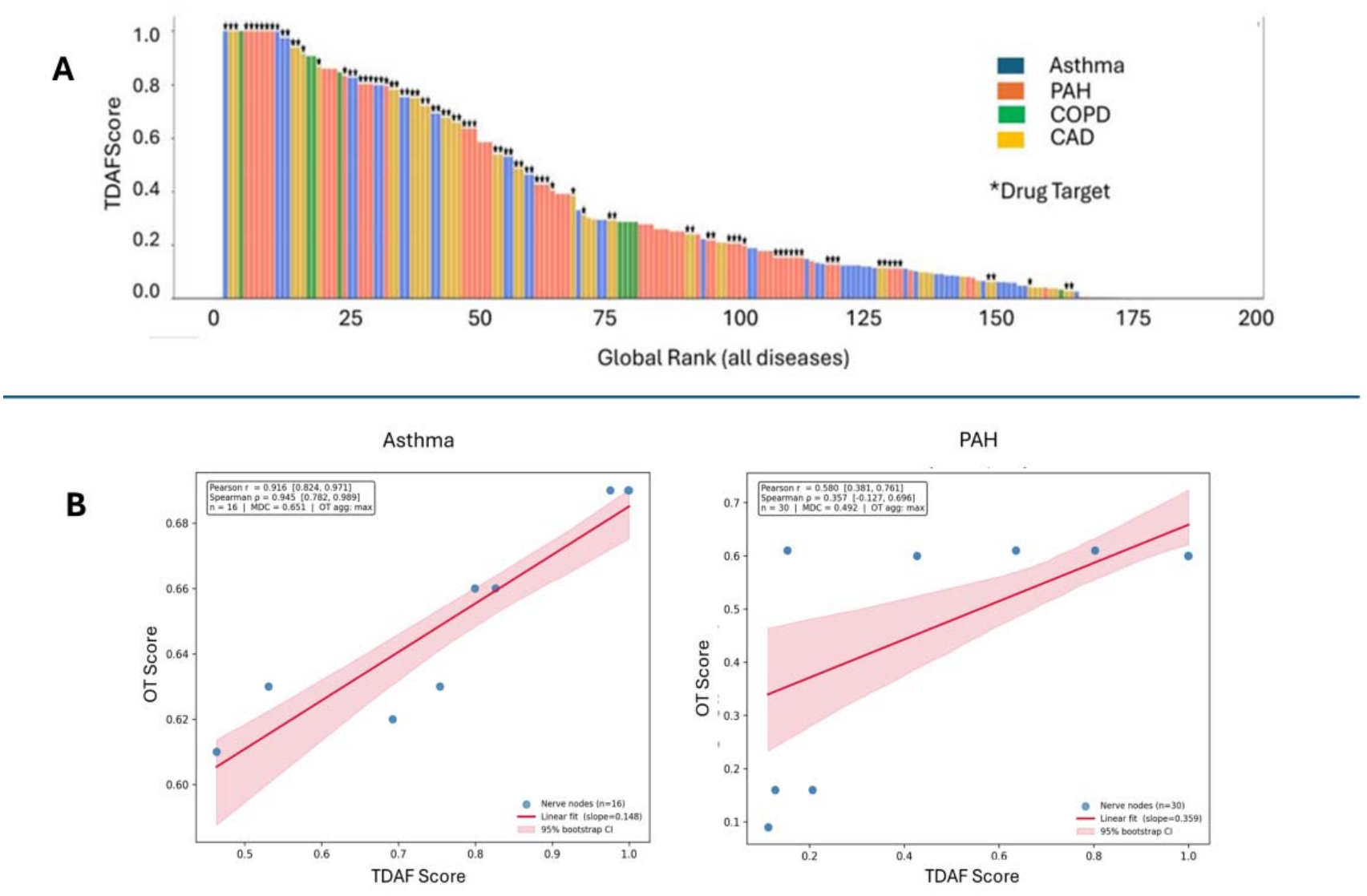
Topological scores and drug-target evidence in the *HLA*-derived modules. (*A*) *TDA*F scores for every Mapper nerve node, pooled across the four diseases and rank-ordered; asterisks mark drug-target-containing nodes. Nodes with *TDA*F score > 0.5 are enriched for drug targets compared with those ≤ 0.5 (χ^2^ = 9.31, *P* = 0.0023). (*B*) *OTS* versus *TDA*F score for drug-target-containing nerve nodes in asthma (left; *n* = 16) and PAH (right; *n* = 30). Red line, ordinary least-squares fit; band, 95% bootstrap CI, generated by a paired, protein-overlap-aware (cluster) bootstrap because nerve nodes share proteins. Asthma, *r* = 0.916 (ρ = 0.945); PAH, *r* = 0.589 (ρ = 0.357).

These associations should be interpreted cautiously. The bottleneck and Wasserstein quantities used here are computed against the empty diagram and are, therefore, closely related to elementary barcode magnitudes, and drug-target identity enters several stages of the conventional analysis (cf., *Discussion*). Most importantly, the *OTS*–*TDA*F correlation was not reproduced in the *ELI* set analysis: node *OTS* and *TDA*F score were weakly correlated or uncorrelated at every cutoff (*r* = −0.14 to 0.32), and every protein-overlap cluster-bootstrap 95% CI at the 90th percentile and the median included zero (*SI Appendix*, Text S9). Plausible contributors to this construction inconsistency include the dependence of *TDA*F components on node size, which varied much less under the equal-count cover; the use of drug-target information in the conventional module construction; and the smaller number of overlapping nodes on which the original estimate rested.

Drug targets outside the *LCC* were partly recoverable by an independent route. A diffusion metric over the full weighted interactome (*Materials and Methods*) ranked the 88 PAH drug targets lying outside the *LCC* above the non-target background, with recovery increasing as interaction weights were removed (AUROC 0.58 under physical weighting to 0.69 on the unweighted topology, *P* < 0.0001). Asthma showed the same trend from a lower baseline (AUROC 0.51 to 0.66, *P* = 0.002), whereas the 35 CAD targets outside the *LCC* were not recovered (AUROC 0.52 to 0.46). Because these targets are rare, the practical gain is modest: at the unweighted setting, the top decile of the PAH ranking contained 1.5% targets against a 0.54% baseline (*SI Appendix*, Text S6).

### In the Expanded LCC-independent (*ELI*) Construction, Distant Disease Proteins Are Placed Largely by Network Distance

The *ELI* construction allowed us to ask where seeds lying outside the seed *LCC* (“distal seeds”) are placed by Mapper (Fig. 5 and Table 2). Every distal seed entered the nerve, and at least 98% shared a node with a seed in the *LCC* (“proximate seed”) at every cutoff. Non-seed connectors did so equally often, however, so the informative comparison is with connectors at the same hop distance from the *LCC*. In asthma and CAD, the excess proximate co-membership of distal seeds over hop-matched connectors was close to zero at every cutoff (|excess| ≤ 0.023, *P* ≥ 0.42). In PAH and COPD, distal seeds at the 90th percentile shared nodes with proximate seeds more often than their distance alone predicted (+0.139, *P* = 0.001; +0.104, *P* = 0.005), but this excess declined or disappeared as lower-scoring proteins were added (Fig. 5 *B*, *E*, and *H*). For the most strongly associated PAH and COPD proteins, Mapper may, therefore, reflect disease association beyond network distance; otherwise, the placement of distal seeds is largely explained by distance.

**Fig. 5.**
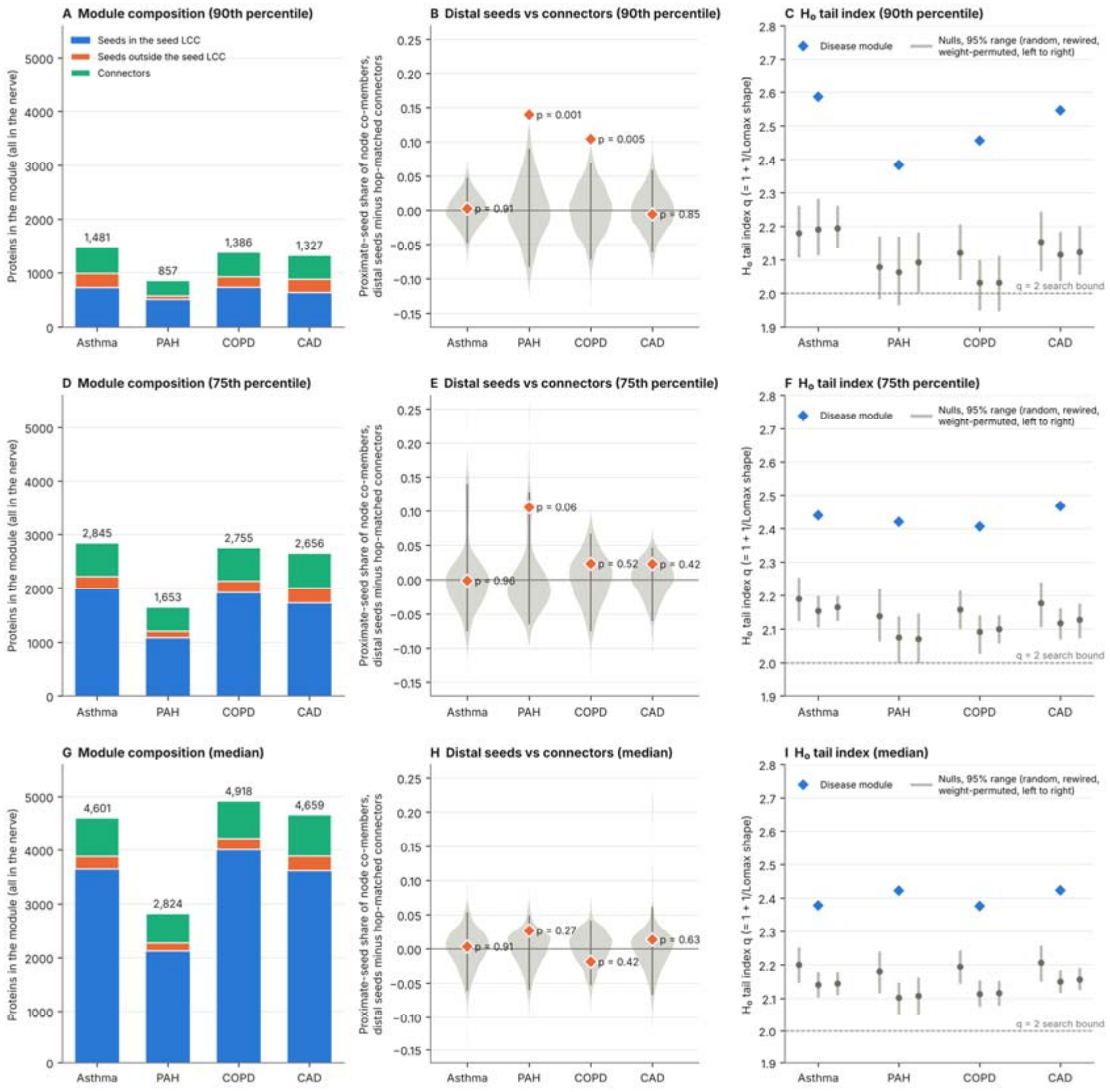
The expanded *LCC*-independent (*ELI*)-derived disease modules at the 90th-percentile (*A*–*C*), 75th-percentile (*D*–*F*), and median (*G*–*I*) cutoffs. (*A*, *D*, and *G*) Composition of each module, every protein of which lies in the Mapper nerve: seeds in the seed *LCC*, seeds outside it (distal), and non-seed connectors. (*B*, *E*, and *H*); proximate-seed share of node co-members for distal seeds minus that of hop-matched connectors (diamonds) against its within-hop permutation null (gray violins, 2,000 permutations; bars, 95% range); *P* values are two-sided. (*C*, *F*, and *I*). Unbounded *H_0_* tail index (*q* = 1 + 1/*c*, Lomax shape *c*) for each disease module (blue) against the 95% ranges of random, rewired, and weight-permuted nulls (gray, left to right). Dashed line, *q* = 2 upper bound of the *q*-exponential fit.

Modules grown from the full seed sets also required fewer non-seed connectors than modules grown from degree-matched null seed sets at every cutoff and in every disease, and a smaller fraction of *H_0_* merges passed through connectors (Table 2 and *SI Appendix*, Text S9). Disease proteins, thus, appear to be joined to one another more directly than random proteins of matched degree.

### Nonadditive Statistics of Persistence

We next asked whether persistence lifetimes in disease modules follow exponential statistics. We fitted the finite bar lengths of each module’s filtration with a *q*-exponential distribution, which reduces to the exponential at *q* = 1 and acquires a power-law tail for *q* > 1 (19, 20). We then compared the fits with five other two-parameter families and with three null ensembles: size- and degree-matched random protein sets, degree-preserving rewired modules, and modules with permuted edge weights.

In the *HLA*-derived modules, component (*H_0_*) lifetimes were heavier-tailed than exponential in all four diseases (`q`O = 1.10 to 1.29; every profile-likelihood 95% CI excluded 1; Holm-adjusted likelihood-ratio *P* ≤ 1.3 × 10^−5^), and they were more homogeneous than in matched random protein sets (Δ*q* = −0.31 to −0.51; empirical *P* = 0.005 in each disease) (*SI Appendix*, Fig. S5). Weight permutation reproduced the observed *`q`*□, whereas rewiring shifted it toward 1, indicating dependence on module wiring rather than on the assignment of weights. Several qualifications apply: the heavier tail was carried largely by a small cluster of components persisting to near the top of the filtration, the estimate depended on the mapping from interaction weights to distances, and part of the contrast with random sets restates the greater connectivity of disease proteins (*SI Appendix*, Text S4 and Figs. S6–S8). In the *ELI*-derived modules, *H_0_* lifetimes were better described by a lognormal distribution, and the unbounded tail index separated modules from null ensembles in the opposite direction, largely as a re-expression of broader log-scale spread (*SI Appendix*, Text S9). We, therefore, do not regard the *H_0_* results as robust to construction.

By contrast, while loops (*H_1_*) gave no consistent signal in the *HLA*-derived modules, which contain too few loops for stable estimates (*SI Appendix*, Fig. S7), they were informative in the *ELI*-derived modules. There, a *q*-exponential with *q* > 1 was identifiable and AIC-preferred in most modules and in all four diseases at the median cutoff (*q*□ = 1.36 to 1.51), whereas PAH *H_1_* lifetimes at the two higher cutoffs were close to exponential (Table 2). Two results held in all twelve disease–cutoff combinations (Fig. 6). First, disease modules formed 102 to 379 loops between random protein sets of the same size and degree (4 to 143 loops) and rewired or weight-permuted modules (244 to 2,696 loops). Second, the *H_1_* tail of each module, computed on the metric of its own graph, was heavier than in every rewired and weight-permuted replicate (module *q*□ = 1.11 to 1.76 vs. null maxima of 0.83 to 1.14; empirical *P* = 0.048 to 0.056, the smallest attainable with 17 to 20 replicates). Placing a module’s own weights on randomly chosen edges of the same graph, thus, produced three to seven times as many loops, which closed quickly. One interpretation is that the observed arrangement of interaction weights suppresses most cycles and leaves a heavy-tailed remainder, a pattern that an exponential description would not capture. The *H_1_* tail index did not separate disease modules from random protein sets, which form too few loops for reliable estimation; against random sets, the distinguishing feature was the number of loops.

**Fig. 6.**
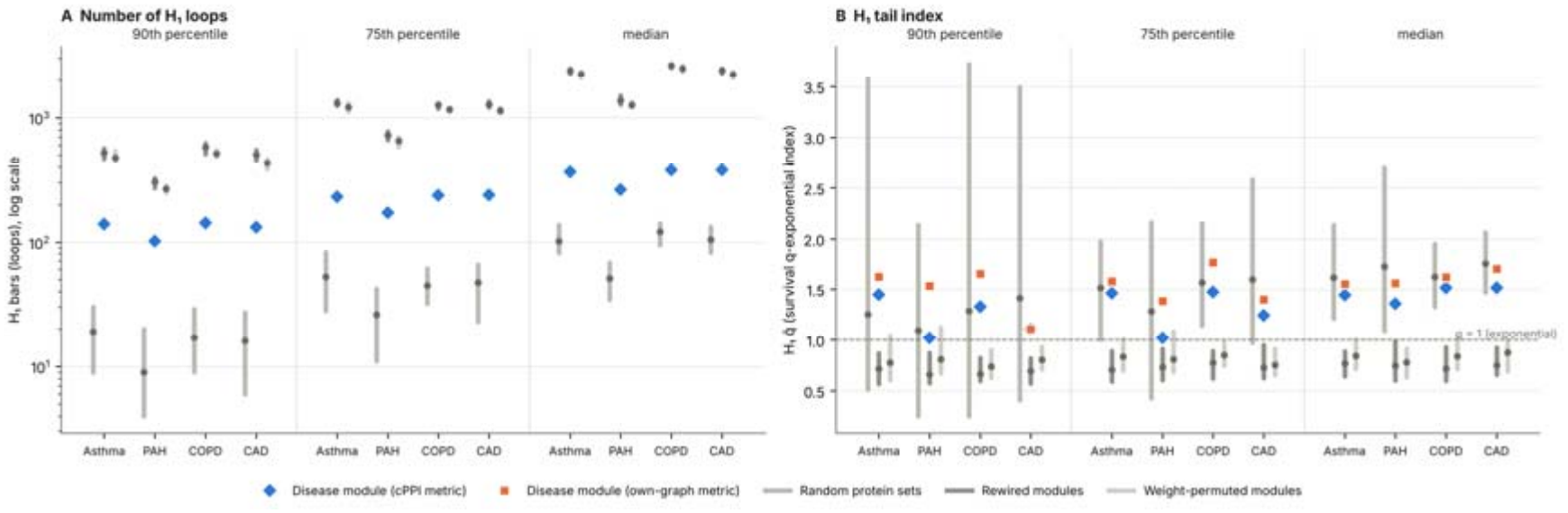
Loop (*H_1_*) persistence of the *ELI*-derived disease modules against null ensembles. (*A*) Number of finite *H_1_* bars (loops, log scale) and (*B*) *H_1_* tail index (survival *q*-exponential index; 1, exponential; below 1, lighter than exponential) at the 90th-percentile (left), 75th-percentile (middle), and median (right) cutoffs. Blue diamonds, disease module on the *cPPI* metric; orange squares, the same module on its own-graph metric, which is the reference for rewired and weight-permuted nulls (its loop count is within a few loops of the *cPPI* value and is not shown in *A*). Gray bars, 95% ranges (dots, medians) of random protein sets, rewired modules, and weight-permuted modules, left to right.

A phenomenological mean-field model of the module graphs converged in every disease. Its apparent transition points, however, appeared to reflect the size and weight scale of the coupling matrix more than disease-specific organization (*SI Appendix*, Text S4 and Table S3).

### Long-Lived Loops Connect Disease-Specific Units to Hub Proteins

*H_1_* persistence measures how long alternative routes through a module survive before a shortcut makes them redundant. Representative cycles of the two longest-lived loops in each *ELI*-derived module at the median cutoff were biologically specific (Fig. 7). In asthma and COPD, a chemokine–receptor loop, CCL13–CCR2–CCL24–CCR3, ranked first or second. The longest COPD loop joined the cytochrome P450 monooxygenases CYP2A13, CYP2A6, and CYP2A7, which participate in the metabolism of nicotine and tobacco-derived carcinogens. The longest PAH loop joined the NADPH oxidase subunits CYBA (p22phox) and NOX1, and the second joined adrenomedullin to the calcitonin receptor; the CAD loops joined NPY, PYY, and NPY5R, and CYP2C19 and CYP2C9. These loops share a common architecture: a ligand–receptor or enzyme-family unit held together by weak, specific interactions on one side and closed on the other by strongly weighted hub proteins (for example, VIM, GSN, SRC, FLNA, and 14-3-3 proteins). They were also reproducible across cutoffs: the chemokine loop ranked first or second in asthma and COPD at both the 75th percentile and the median, and the CYP2C loop ranked among the top two in CAD at both cutoffs.

**Fig. 7.**
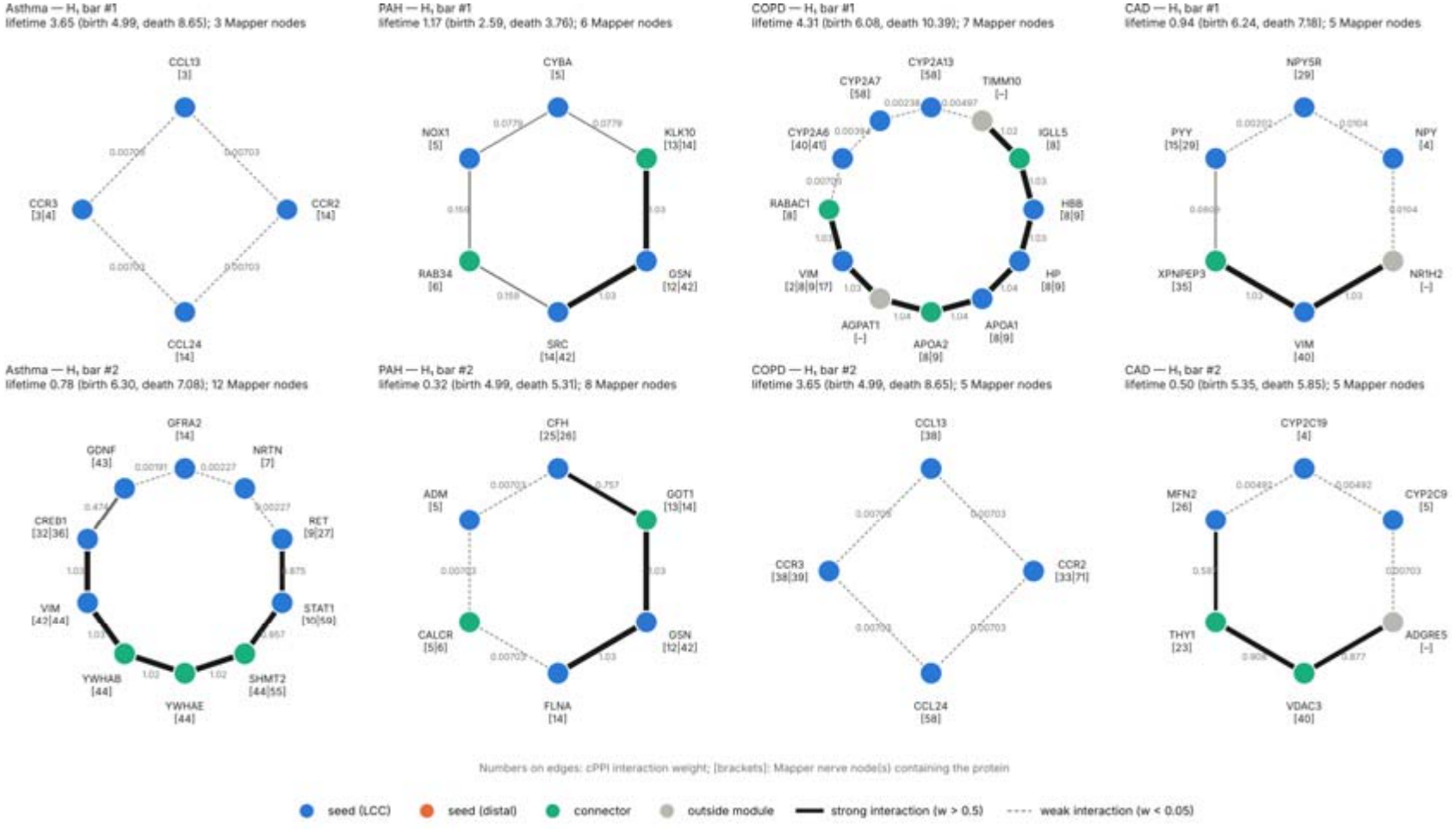
Representative cycles of the two longest-lived *H_1_* bars in each *ELI*-derived disease module (median cutoff). Each panel shows the loop closed at the bar’s birth scale and expanded into *cPPI* shortest paths. Node color indicates protein class (blue, seed in the seed *LCC*; green, non-seed connector in the module; gray, *cPPI* protein outside the module on the shortest path); edge labels give *cPPI* interaction weights (thick, strong; dashed, weak); brackets give the Mapper nerve node(s) containing each protein. Panel titles give the bar’s lifetime, birth, and death on the −log(*w*/*w*_max_) scale and the number of nerve nodes the loop spans.

Long-lived loops were not, however, specifically positioned between Mapper units. Although the longest loops spanned more nerve nodes than shorter loops (median 6 to 8 vs. 5; Mann–Whitney *P* < 0.001), 89 to 94% of all loops crossed node boundaries, and after adjustment for loop size and formation scale, lifetime added a small independent effect in PAH (*P* = 0.04) and CAD (*P* = 0.004) and none in asthma or COPD. The long loops are, therefore, best interpreted as redundant routes connecting disease-specific signaling or metabolic units to the module’s hub core. Because a homology class has many representative cycles, those shown are the shortest at birth rather than unique.

## Discussion

We have explored a topological, glocal representation of disease modules in the human interactome and compared it with the conventional, locality-based definition. The comparison was made under two constructions, and the results that we regard as most robust are those that held under both.

The first such result concerns resolution. A connected component reports no internal partition by definition, whereas the Mapper nerve divided each module into dozens of overlapping units, of which roughly one in five was enriched for coherent pathways, several-fold more often than size-matched or null expectations. The asthma node grouping leukotriene, adrenergic, muscarinic, and phosphodiesterase components, a pathobiological axis that is fragmented in the *LCC*, illustrates what such a partition can make visible. At the same time, conventional community-detection and clustering methods achieved higher enrichment fractions on the same protein sets. The contribution of Mapper, therefore, appears to lie less in the partition itself than in placing a functional partition, persistence descriptors, and distant disease proteins within a common framework. Strong interactions among disease proteins run between topological communities rather than within them: weighted and unweighted modularity of the same subgraph differ in sign against the same null. The weighting of interactions, which a binary interactome discards, therefore carries information that is not merely a refinement of the topology but partly opposed to it — consistent with the loop analysis, in which a module’s own weights placed on randomly chosen edges produced three to seven times as many loops.

The second robust result concerns connectivity. Disease proteins were more interconnected than degree-matched random proteins in both constructions, as reflected in *LCC* and core-tier *z*-scores and in the smaller number of connectors needed to join them. This is consistent with the local connectivity hypothesis (2, 3). Our analyses also suggest, however, that the fraction of disease proteins retained by the *LCC* depends strongly on how interactions are assembled: approximately one-third in the *HLA* analysis based on a precompiled adjacency matrix, but nearly all in the *ELI* analysis based directly on the *cPPI*. Statements about how much of a disease lies outside its module should, therefore, specify the construction used.

The third result concerns the weighted loop structure of disease modules. In the *ELI*-derived modules, loop lifetimes were heavy-tailed and heavier than in rewired or weight-permuted modules, and the longest-lived loops shared an architecture in which weakly interacting, disease-specific ligand–receptor or enzyme-family units are closed by strongly weighted hub proteins. Nonadditive *q*-entropy statistics provide a compact description of this departure from exponential behavior. We treat *q*□ as a descriptive index of the shape of the lifetime distribution; the *q*-exponential is the distribution that maximizes (nonadditive) entropy under escort-mean constraints (20), and for *q* > 1 it is equivalent to a Lomax (Pareto II) form. Approximately 90% of loops cross Mapper node boundaries, which suggests that the disease module is better described as specific units joined by redundant routes through the hub core than as a single block. Furthermore, the weak sides of the long loops are disease-specific: CCL13–CCR2–CCL24–CCR3 in asthma and COPD, CYBA–NOX1 in PAH, the CYP2A family in COPD, while the closing hubs are generic. This finding suggests that disease specificity sits in the weakly coupled arms, while a hub core (shared across diseases) provides mechanistic closure.

Several conclusions of the *HLA* analysis did not carry over to the *ELI* construction. These include the low *LCC* coverage, the small size of coherent nodes, the homogeneity of component (*H_0_*) lifetimes relative to random protein sets, the mean-field transition points, and the correlation between topological scores and drug-target evidence. We consider these consequences of the locality-first construction rather than general features of disease modules. The two constructions are, thus, complementary: a locality-first construction asks how a prespecified core can be resolved, whereas a set-first construction asks what structure disease proteins form when no core is assumed.

The limitations of this study are several. The drug-target reference (*OTS*) aggregates heterogeneous evidence and is intrinsically noisy. Drug-target identity enters both the candidate universe and several score variants of the conventional analysis, so we report descriptive organization separately from predictive evaluation and restrict the latter to grouped, nested cross-validation in which label-derived quantities are estimated within training folds. Mapper nodes overlap, so node-level tests are not independent; our permutation nulls control for node size and protein universe but not for this dependence, which we address with protein-clustered resampling where possible. Pathway enrichment depends on annotation version, background, and multiple-testing control, and over-representation within a node does not establish causal pathway membership. Bridge scores are distance-based summaries rather than persistent-homology functionals, and the bottleneck and Wasserstein distances to the empty diagram are magnitude summaries of the barcode. The statistical-mechanical model is phenomenological: its spin variables are not observed states and no temperature is calibrated. Finally, all results inherit the incompleteness and study bias of the underlying interactome. Whether *TDA*-based modules become more informative as successive interactome releases become available, as the glocal view would predict, is a testable question for future work.

With these qualifications, our results suggest that *TDA* can provide a functional partition of disease modules that proximity-based definitions do not, together with descriptors of weighted loop structure that distinguish disease modules from rewired networks. These features may help to reframe and redefine disease biology, to relate distant disease proteins to the module core, and to prioritize candidate therapeutic targets.

## Materials and Methods

Full methods, including all equations and parameter settings, are given in *SI Appendix*, Text S1.

### Interactome and Disease-Protein Sets

Analyses used a weighted comprehensive human interactome (*cPPI*; 17,350 proteins) (23, 24), with edge weights derived from protein abundance (PaxDB (25)) and binding affinity (PPB-Affinity (26)). Interaction weights *w_ij_*0 (0, *w*_max_] were converted to path lengths by a single mapping, *l_ij_* = −log(*w_ij_*/*w*_max_), applied identically at every stage at which shortest paths were computed; *l* = 1/*w* was evaluated as a sensitivity analysis. Seed sets were drawn from DisGeNet and Open Targets based on gene–disease association scores. The *HLA* analysis used curated high-confidence (90^th^ percentile) seed sets (DisGeNet v.7.0, OpenTargets v.24.09) (Table 1). The *ELI* analysis used each disease’s more comprehensive disease-protein set (expanded DisGenNet v.26.3, OpenTargets v.26.09) at the 90^th^ percentile, 75^th^ percentile, and median of its association-score distribution (Table 2). Proteins scoring ≥ 0.1 formed the core tier for the *HLA* analysis.

### LCC Construction

Two seeds were linked if directly adjacent or if joined through one intervening connector protein adjacent to at least two seeds; connectors served as scaffolding rather than members. *LCC* significance was assessed against 200 degree-matched random seed sets of the same size.

### Module Construction and Mapper

In the *HLA* analysis, seeds were combined with connector proteins satisfying at least one bridging criterion (seed–seed, seed–drug target, or two-hop paths) into a hybrid graph, and a greedy search over connector additions optimized a graph-theoretic objective (component count, cycle rank, a size penalty, and a weighted seed-adjacency reward). In the *ELI* analysis, modules were assembled from the shortest paths realizing the *H_0_* merges of the whole seed set in the weighted *cPPI*. Mapper used a two-dimensional lens (first metric multidimensional-scaling coordinate and a *k*-nearest-neighbor density estimate) covered by overlapping cells, with clustering within cells; nerve nodes sharing at least one protein were joined. In the *ELI* analysis, a single rank-based cover (10 equal-count cells per axis, overlap 0.25, one average-linkage cluster per cell) was fixed on the 75th-percentile sets by a tuning rule declared before the final run and applied unchanged to the other cutoffs.

### Null Models for Module and Nerve Statistics

Two families were used. Gene (protein)-set nulls replace the proteins and rebuild the construction: random sets of the same size, matched on degree or weighted degree by log-quantile binning. Graph nulls retain the observed proteins and perturb the wiring: degree-preserving double-edge swaps (10 per edge, weight multiset carried along) and permutation of the edge-weight multiset across the existing edges. Because a constructed module is selected partly for connectivity, gene-set nulls are confounded on the module arm whereas graph nulls are not, being conditioned on the protein set and, for rewiring, on the within-module degree sequence. Statistics a weight permutation cannot alter were declared in advance and suppressed. Replicates: 500 protein-level, 100 where the nerve was rebuilt.

### Persistent Homology and *TDA*F Score

Vietoris–Rips filtrations were computed on the weighted shortest-path distance matrix. Disconnected components were handled by computing persistence per component and reporting essential *H_0_* bars explicitly, without imputing finite distances. For each finite bar *i* with birth *b_i_* and death *d_i_*, the normalized lifetime is

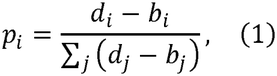

and the persistence entropy is *H*_pers_ = −Σ*_i_ p_i_* ln *p_i_*. Bottleneck and Wasserstein magnitudes against the empty diagram, and the standard deviation of the first persistence landscape (27), were computed per nerve node for *H_0_* and *H_1_*, min–max normalized, and averaged to give the *TDAF* score.

### Drug-Target Evaluation

Drug targets and their disease-specific *OTS* values were taken from Open Targets. Associations between node *TDAF* scores and *OTS* were assessed by Pearson and Spearman correlation with paired, protein-overlap-aware cluster bootstrap CIs. Failed-trial targets were curated from the literature and compared between methods by McNemar’s test.

### Pathway Enrichment

Protein sets in nerve nodes were tested for over-representation by hypergeometric testing against GO Biological Process (2021), Reactome (2022), and KEGG (2021 Human) terms (8,170 terms), using the module protein universe as background and Benjamini–Hochberg false-discovery-rate control. Observed enrichment fractions for the HLA set were compared with 200 size-matched random protein sets from the same universe and, in the *ELI* analysis, with null nerves.

### Nonadditive Statistics

Finite bar lengths *ℓ* = *d* − *b* were fitted by maximum likelihood with the *q*-exponential density, whose survival function is

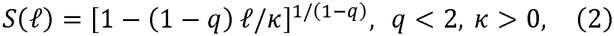

and compared with the nested exponential (*q* → 1) by likelihood-ratio test with Holm adjustment across diseases, with profile-likelihood 95% CIs for *q*, and with lognormal, Weibull, gamma, and Pareto fits by AIC. Where the bounded fit reached *q* = 2, the unbounded tail index *q* = 1 + 1/*c* was obtained from the Lomax shape *c*. Null ensembles comprised size- and degree-matched random protein sets, degree-preserving rewired modules, and weight-permuted modules.

### Diffusion Recovery

Diffusion coordinates were obtained by the Coifman–Lafon construction (28) on the full weighted interactome, with conductance *g_ij_* = *w_ij_*^γ^ swept from γ = 1 (physical weighting) to γ = 0 (unweighted topology). Proteins outside the *LCC* were scored by their diffusion anchoring to *LCC* landmarks, and recovery of drug targets was quantified by AUROC, precision–recall measures, and leave-one-seed-out analysis.

### Data, Materials, and Software Availability

All processed data matrices, tabular datasets, and custom analysis scripts generated in this study have been deposited in Zenodo (DOI: 10.5281/zenodo.24685920) and will be made publicly available upon publication. During peer review, the files can be accessed privately by editors and reviewers via the following link: [https://zenodo.org]. Upon publication, the active codebase will also be publicly maintained on GitHub at [https://github.com].

## Acknowledgments

We thank Rose Cannistraro for expert technical assistance. This work was supported in part by NIH grants HL155107 and HL166137 and by American Heart Association grants 957729 and MERIT 1185447 (to J.L.).

