## Supporting Information for "Topological Data Analysis Reveals Functional Substructure in Disease Modules of the Human Interactome"

Corresponding author: Joseph Loscalzo. Email: jloscalzo@bwh.harvard.edu

**This PDF file includes:**

Supporting text (Texts S1 to S8)
Figures S1 to S10
Tables S1 to S3
SI References

Supporting Information Text

Text S1. Detailed Methods

S1.1. *TDA* analysis of the disease module

As an alternative to conventional *LCC* augmentation (Text S3), a point-cloud approach based on *TDA* can be used to identify the disease module (*DM*). We begin with the seed proteins, whose position in the cloud is defined by the weighted comprehensive *PPI* (*cPPI*) adjacency matrix (1, 2). We add connector nodes that satisfy at least one bridging criterion: a one-hop neighbor of distinct seeds (seed–seed bridge); a one-hop neighbor of a seed and a drug target (*DT*) simultaneously (seed–*DT* bridge); or a two-hop path connecting seeds, or a seed and a *DT*, through a non-seed intermediary. This approach generates a deliberately inclusive hybrid graph (*HLA*-derived) on which all downstream *TDA* is run.

The *TDA*-based *LCC*-anchored module is found by a greedy search algorithm that optimizes a composite objective with three terms: a topological term penalizing excess connected components (*β_0_*) and independent cycles (*β_1_*) relative to hybrid-graph size, favoring a single, topologically simple module; a size penalty discouraging unnecessary connector additions; and a bridge-score reward preferring connectors between seeds and *DT*s. Edge weights are based on protein abundance (PaxDB) and binding affinity (PPB-Affinity).

The pipeline has three stages, which are distinct and are evaluated separately. (*i*) Seed-preserving graph selection: a greedy search over connector additions, scored by a graph-theoretic objective, namely the number of connected components and the cycle rank, *e* − *v* + *c*, of the induced subgraph, a size penalty, and a mean weighted seed-adjacency reward (*A*_seed_). No filtration is constructed and no persistence is computed at this stage. Because the seed set is retained by construction, exact reproduction of module size is a property of that constraint and is not evidence that persistent topology recovers disease biology. (*ii*) Mapper partition: a cover of a two-dimensional lens followed by clustering within cells. (*iii*) Persistent-homology description: Vietoris–Rips filtration and persistence summaries computed on each Mapper cluster.

Interaction affinities *w_ij_* ∈ (0, *w*_max_] are converted to path lengths by a single defined mapping, *l_ij_* = −log(*w_ij_*/*w*_max_), applied identically at every stage at which shortest paths are computed. Under this mapping, a path length is the negative logarithm of the product of its affinities, and a strongly interacting chain is, therefore, short. Results under the alternative *l* = 1/*w* are reported as a sensitivity analysis for the *q*-exponential lifetime analysis (Text S4).

We next apply a Vietoris–Rips filtration over the distance matrix (a computationally efficient clique-complex approximation of the Čech filtration), or a weight threshold, to build simplicial complexes. A Mapper-style reduction then coarse-grains the space. A two-dimensional lens (a one-dimensional multidimensional-scaling coordinate and a *k*-nearest-neighbor density estimate) is covered by overlapping rectangular cells; within each cell, points are partitioned by *k*-means; each resulting cluster becomes a nerve node, and two nerve nodes are joined when they share at least one protein. Cover intervals are constructed with width equal to range/[1 + (*B* − 1)(1 − *g*)] for *B* intervals per axis at gain *g*, so that the intervals span the full lens range and every input protein is asserted to belong to at least one cell; proteins failing this assertion are recorded and the run is treated as invalid. We record pairwise cluster intersections only and do not construct higher-order simplices. Clustering is performed in the lens coordinates, which departs from the usual pullback-clustering formulation. This approach yields a lower-dimensional meta-graph of disease-relevant clusters, i.e., the *DM* at the cluster level.

Where the induced graph is disconnected, unreachable pairs have infinite distance. We compute persistent homology per connected component and report H_0_ essential bars explicitly rather than completing the dissimilarity matrix with an imputed finite value. Where an imputed completion is used for comparison, the imputation constant is stated and the resulting component deaths and bridges are identified as partly reflecting that constant.

To characterize persistent homology as a signal for *DM* detection, we first define the lifetime of each finite persistence bar as a probability:

$$p_{i}=\frac{d_{i}-b_{i}}{\sum_{j} \left( d_{j}-b_{j} \right)} \left( S1 \right)$$

where *b_i_* and *d_i_* are the birth and death of the *i*th bar, applied separately to the *H_0_* and *H_1_* persistence diagrams (barcodes). The Shannon–Gibbs entropy for topological persistence is:

$$H_{\mathrm{pers}}=-\sum_{i} p_{i}\ln p_{i}, p_{i}>0 \left( S2 \right)$$

Other *TDA* features (*TDA*Fs) follow. The bottleneck distance (per nerve node) is:

$$d_{B}\left( diag,⌀ \right)=\max_{i}\frac{d_{i}-b_{i}}{2} \left( S3 \right)$$

The Wasserstein distance (per nerve node) is:

$$d_{W}\left( diag,⌀ \right)=\left( \sum_{i} \left( \frac{d_{i}-b_{i}}{2} \right)^{p} \right)^{1/p} \left( S4 \right)$$

Lastly, the landscape deviation (per nerve node) derives from the first persistence landscape λ_1_(*t*) (3):

$$\lambda_{1}\left( t \right)=\max_{i}\max\left( 0, \min\left( t-b_{i}, d_{i}-t \right) \right) \left( S5 \right)$$

It is evaluated on a grid of 200 points in [*a*, *b*] (minimum birth to maximum death); the landscape deviation is the standard deviation of λ_1_ across the grid, computed separately for H_0_ and H_1_. Min–max normalization is applied to each feature, and features are averaged across homology dimensions to compute the *TDA* feature score (*TDA*F score).

The bottleneck and Wasserstein quantities reported per nerve node are computed against the empty diagram. Under the *L*_∞_ convention, the bottleneck distance to the empty diagram equals half the longest finite lifetime; these are, therefore, magnitude summaries of the barcode, and they are strongly correlated with each other and with maximum persistence. We report them alongside the elementary comparators to which they are related: longest lifetime, total persistence, bar count, and cluster size.

Divergences between barcodes are computed on a single predeclared lifetime grid: lifetimes are binned onto common edges (log-spaced, 32 bins), separately for *H_0_* and *H_1_*, and the resulting normalized histograms are compared. Bars are not aligned by index because position *k* in one barcode has no correspondence to position *k* in another. Reference distributions are estimated inside training folds only.

As an experimentally grounded reference, we used the Open Targets disease-specific association score per drug target (*OTS*), which aggregates genetic association, somatic mutation, known-drug, affected-pathway, literature evidence, RNA-expression, and animal-model evidence into a continuous normalized value. We then evaluated network-level *TDA*Fs for their concordance with *OTS*, together with seed-set membership (binary), connector-set membership (binary), bridge score (continuous), and bridge-rank score.

The bridge score (*B*) and bridge-rank score (*BR*) are defined as follows. Let *G* = (*V*, *E*) be the weighted hybrid graph, *d*(*u*, *v*) the weighted shortest-path distance, *DM* the *TDA*-defined module (“manifold”), and *O = V \ DM* the extra-manifold set. We define mean distances:

$$\mu_{DM}\left( v \right)=\frac{1}{\left| DM \right|}\sum_{u\in DM} d\left( v,u \right), \mu_{O}\left( v \right)=\frac{1}{\left| O \right|}\sum_{u\in O} d\left( v,u \right) \left( S6 \right)$$

An interpretable bridge score is the extra-minus-intra-manifold mean:

$$B\left( v \right)=\mu_{O}\left( v \right)-\mu_{DM}\left( v \right) \left( S7 \right)$$

with *B*(*v*) > 0 manifold-anchored (bridge-like), *B*(*v*) < 0 peripheral (anti-bridge), and *B*(*v*) ≈ 0 neutral. Because distances are graph-dependent, we normalize by a pooled standard deviation:

$$B_{n}\left( v \right)=\frac{\mu_{O}\left( v \right)-\mu_{DM}\left( v \right)}{\sigma_{v}+\epsilon} \left( S8 \right)$$

where σ*_v_* is the pooled standard deviation of *d*(*v*, *u*). The bridge-rank score compresses this quantity into [−1, 1] via a hyperbolic-tangent map:

$$BR\left( v \right)=tanh\left( \frac{B_{n}\left( v \right)}{\tau} \right) \left( S9 \right)$$

where τ > 0 is a scale parameter (e.g., the median absolute deviation of *B_n_* over the *DT* set). *B*(*v*) and *BR*(*v*) are defined by weighted shortest-path distances and are not derived from persistent homology; no persistence functional is recomputed after adding or removing a protein. They are conditioned on the *TDA*-defined module, are signed, and remain defined for nodes outside the *LCC*, which distinguishes these quantities from betweenness centrality. A separate quantity, *A*_seed_(*v*), the row sum of the weighted adjacency matrix against the seed indicator normalized to its maximum, is used as the reward term in the greedy search described above.

The incremental topology contribution (Δ*R*^2^; main text, Fig. 2*D*) is a normalized log-likelihood enrichment score ranging from 0 to 1 with values near 1 indicating topological dependence and values near 0 indicating limited influence of topology. The seed dominance index (SDI; main text Fig. 2*D*) is a normalized log-likelihood enrichment score ranging from 0 to 1, with values near 1 indicating core-centricity and values near 0 indicating distributiveness.

S1.2. *LCC* construction

To compare *TDA* with proximity on equal footing, we constructed the conventional comparator explicitly. For each disease, seed genes were mapped onto the weighted interactome (17,350 nodes). Two seeds were linked if directly adjacent, or if joined through at most one intervening connector protein (a non-seed adjacent to seeds); connectors adjacent to fewer than two seeds are dangling and were excluded, and connectors serve as scaffolding rather than members. Because this construction permits non-adjacent seeds to be joined, the retention values reported in the main text are an upper bound on what comparable proximity-based methods recover from the same edges.

S1.3. Nonadditive statistical-mechanical characterization

Because persistence landscapes and *OTS* distributions across nerve nodes are heavy-tailed and scale-dependent, we adopted the nonadditive *q*-entropy formalism, which generalizes Boltzmann–Gibbs (BG) statistics through an entropic index *q* and recovers BG as *q* → 1 (4, 5). For each nerve node, we form the normalized persistence-landscape density and compute the continuous *q*-entropy:

$$S_{q}=\frac{1-\int\rho\left( x \right)^{q} dx}{q-1}, S_{q}\underset{q\to1}{\overset{}{\to}}-\int\rho\ln\rho\left( S10 \right)$$

Five distinct probability distributions appear in this work, and their numerical values and *q* optima are not interchangeable: (*i*) normalized finite bar lifetimes per nerve node (used for the *TDA*F score); (*ii*) the normalized persistence-landscape density on a common dimensionless filtration axis (used for the statistical-mechanical analysis); (*iii*) discrete grid masses ρ·*dx* (used to initialize the entropy recursion analysis); (*iv*) the normalized *OTS* distribution; and (*v*) the unnormalized finite *H_0_* and *H_1_* bar lengths of the whole-module filtration (used for the *q*-exponential lifetime analysis).

Under *x* → *ax*, differential Shannon entropy shifts by log *a* and the integral of ρ*^q^* scales by *a*^1−^*^q^*; dividing by the support length, therefore, does not yield a dimensionless or scale-invariant quantity. We instead rescale the filtration coordinate to a single declared module-level reference before forming the density so that entropies are comparable across nerve nodes. Negative differential entropies are admissible and are not interpreted as evidence of a degenerate distribution. For independent subsystems, *S_q_*(*A* × *B*) = *S_q_*(*A*) + *S_q_*(*B*) + (1 − *q*)*S_q_*(*A*)*S_q_*(*B*); for non-negative discrete entropies, *q* < 1 is, therefore, superadditive and *q* > 1 subadditive. Varying *q* reweights the probability distribution: small *q* gives relatively more weight to small probabilities and large *q* to large ones. Under lifetime normalization, a small probability corresponds to a relatively short bar, and under a landscape density it corresponds to a region of the filtration axis, not to a rare long-lived feature; we, therefore, describe the *q* dependence in terms of the distribution actually used rather than in terms of feature rarity. Non-additivity is a property of the chosen entropic functional rather than an empirical property of the diseases.

We constructed an explicitly phenomenological graph model in which each module protein carries a binary variable:

$$\mathcal{H}\left( \sigma\right)=-\sum_{i,j} w_{ij} \sigma_{i}\sigma_{j}-\sum_{i} h_{i} \sigma_{i} \left( S11 \right)$$

with *w_ij_* the interactome edge weights and *h_i_* a spectral diffusion field, *h_i_* = exp(−*t L*_norm_)(seed → *i*), propagating the disease signal from seeds through module topology. The spin variable is a modeling device and is not a measured biological observable; no physical temperature is calibrated and no fluctuation ensemble is observed. Magnetizations *m_i_* are obtained by damped mean-field iteration, with convergence reported per disease. Thermodynamic quantities are computed consistently within this mean-field product measure: the energy is *U* = −½ Σ *w_ij_* *m_i_* *m_j_* − Σ *h_i_* *m_i_*; the entropy is the binary spin entropy *S*_spin_ = Σ*_i_* *s*(*m_i_*), with *s*(*m*) = −[(1 + *m*)/2 · ln((1 + *m*)/2) + (1 − *m*)/2 · ln((1 − *m*)/2)]; the free energy is *F* = *U* − *T*·*S*_spin_; and the heat capacity is *C* = −β^2^ ∂*U*/∂β, evaluated by linear response, which reduces to *β^2^h^2^sech^2^(βh)* in the independent-spin limit. *β** is taken at the peak of *C(β)* where an interior peak exists and is reported as undefined otherwise. Persistence-landscape entropy is reported separately as a geometric covariate of the nerve and does not contribute to *F*. We also report the drug-target susceptibility and the correlation length from the decay of the connected correlation function with hop distance.

We additionally evaluated a recursion-based entropy analysis. The nerve is coarse-grained by heavy-edge matching to obtain, at each level, a node count and a mean degree. Persistence entropy is measured directly at level zero; levels above zero are generated by the pseudo-additive composition *S*^(^*^l^*^+1)^ = [(1 + (1 − *q*)*S*^(^*^l^*^)^)*^k̄^* − 1]/(1 − *q*), which assumes a specified number of independent subsystems. Because entropy is not remeasured at levels above zero, and because overlapping graph clusters with non-integer mean degree do not satisfy that independence assumption, the resulting trend characterizes the recursion under the measured (*N*, *k̄*) sequence and does not measure how empirical persistent homology changes under coarse-graining. For *q* > 1 the recursion increases monotonically toward its fixed point 1/(*q* − 1) rather than to zero. Any *q* at which the slope changes sign is reported with its grid resolution and interpolation status; where no crossing exists, the value is reported as undefined, which is a property of the analytical approach and not evidence of a phase. Separately, we evaluated seed capture, the fraction of seed proteins falling in the top-decile-ranked nerve nodes, as a function of *q*, and report it as an in-sample coverage measure.

To test whether persistence departs from BG statistics, we analyzed the finite bar lengths *ℓ* = *d* − *b* of the whole-module filtration, separately for *H_0_* and *H_1_*, under the declared path-length mapping *l* = −log(*w*/*w*_max_); the mapping *l* = 1/*w* was evaluated as a sensitivity analysis. Bar lengths were fitted by maximum likelihood with the *q*-exponential density

$$f\left( \mathcal{l} \right)=\frac{1}{\kappa}\left[ 1-\left( 1-q \right) \mathcal{l/}\kappa\right]^{q/\left( 1-q \right)} \left( S12 \right)$$

whose survival function is *S(ℓ) = [1 − (1 − q)ℓ/κ]^1/(1−q)^*, with *q* < 2 and scale κ > 0. The exponential is recovered as *q* → 1; for *q* > 1 the tail is a power law, and for *q* < 1 the support is bounded, *ℓ* < κ/(1 − *q*). *q* was searched over [−2, 2). For *q* > 1 the *q*-exponential is a reparameterization of the Lomax (Pareto II) distribution so that a good fit characterizes the shape of the lifetime distribution.

The *q*-exponential was compared with the nested exponential by likelihood-ratio test (LRT), *2[log L(q̂, κ̂) − log L(1, κ̂_1_)]* referred to χ^2^_1_, with Holm adjustment across the four diseases within each homology dimension and transform. A 95% interval for *q* was taken from the profile likelihood as the set of *q* with profile deviance *2[log L(q̂) − log L(q)]* ≤ 3.84; a module was taken to support *q* ≠ 1 only if *q* = 1 lay outside this set. For display, survival is plotted on *q*-logarithmic axes, ln*_q_* *S* = (*S*^1−^*^q^* − 1)/(1 − *q*) evaluated at *q* = *q̂*, on which a *q*-exponential is the straight line −*ℓ*/κ. Relative goodness of fit against four other two-parameter families (lognormal, Weibull, gamma, and Pareto) was compared by the Akaike information criterion (AIC). Sensitivity to the short-bar bulk was assessed by refitting after excluding bars below the 10th, 25th, and 50th percentiles of *ℓ*.

Three null ensembles were evaluated for *H_0_*. (*i*) Random modules: 200 protein sets per disease drawn from the cPPI and matched to module size and degree distribution by degree-binned sampling, each passed through the same filtration and fit. Δ*q* is the observed *q̂* minus the null median, and the empirical lower-tail *P = [1 + #(q̂_null_ ≤ q̂_obs_)]/(N + 1)*, whose minimum for *N* = 200 is 0.005. (*ii*) Rewired modules: degree-preserving edge exchanges on the module graph, with edge weights carried by the exchanged edges. (*iii*) Weight-permuted modules: module topology fixed and edge weights permuted across edges. Null ensembles were not computed for *H_1_* in the conventional analysis.

S1.4. Pathway enrichment of Mapper nerve nodes

Protein sets for each nerve node were tested for pathway over-representation by hypergeometric test against GO Biological Process (2021), Reactome (2022), and KEGG (2021 Human) terms (8,170 terms in total), using the *DM* protein universe as background and Benjamini–Hochberg false-discovery-rate control [threshold 0.1]. To establish that coherence is not an artifact of node size or of the module universe, we compared the observed fraction of enriched nodes with a null distribution from 200 size-matched random gene sets drawn from the same universe (empirical permutation). Cross-disease sharing was assessed by pooling per-node enriched terms and computing (*i*) the recurrence of each pathway across diseases and (*ii*) the mean pairwise Jaccard similarity of disease pathway repertoires against a 500-fold label-permutation null.

To test whether the observed functional coherence requires the Mapper construction, we compared it against ordinary partitions of the same protein set at matched cluster-size distribution and matched coverage: Leiden and Louvain community detection, spectral (diffusion) clustering, and fixed-radius graph neighborhoods. Each full pipeline was additionally rerun on degree- and strength-preserving graph nulls, and coherence was evaluated on a held-out annotation snapshot where parameters had been chosen using annotations.

S1.5. Diffusion recovery of drug targets beyond the *LCC*

To address whether the disease-associated proteins excluded by the constrained *LCC* can be recovered directly from the interactome, we defined a diffusion metric over the full weighted human interactome (17,350 proteins). Diffusion coordinates were obtained by the Coifman–Lafon construction (6) from the leading nontrivial eigenpairs of the row-normalized graph, and each protein outside the *LCC* was scored by its diffusion anchoring to *LCC* landmarks (combining mean landmark distance with nearest-landmark merge scale). Because diffusion couples proteins in proportion to edge conductance, we set the conductance to a monotone power of the interaction weight, *g_ij_* = *w_ij_*^γ^, and swept γ from the physical weighting (γ = 1) through progressive compression to the unweighted topology (γ = 0), isolating the contribution of interaction strength from that of connectivity. Recovery of known drug targets lying outside the *LCC* was quantified by the area under the receiver operating characteristic curve (AUROC) and by a leave-one-seed-out (LOSO) test in which the effect of each protein on the in-*LCC DT* inclusion set is assessed.

S1.6. Expanded LCC-independent (*ELI*) set analysis

To test whether the topological constructions depend on the restricted, high-confidence seed sets of the conventional *HLA* analysis (based on DisGeNet v.7.0, OpenTargets v.24.9), the pipeline was repeated on expanded disease-protein sets (based on the recently expanded DisGeNet v.26.3, OpenTargets v.26.09) independent of the *LCC* (*ELI*) at three cutoffs of each disease’s gene–disease association score (combined) distribution: the 90th percentile (asthma 993; PAH 572; COPD 926; CAD 881 proteins), the 75th percentile (asthma 2,217; PAH 1,205; COPD 2,134; CAD 2,000), and the median (3,883; 2,272; 4,216; 3,890). Proteins scoring ≥ 0.1 form the core tier. The seed *LCC* (direct intra-seed edges) and the anchored *LCC* (one-connector bridging, Text S1.2) were computed as before and compared with 200 degree-matched random seed sets of the same size. Disease modules were assembled from *H_0_* merge paths in the weighted interactome, and module size, connector count, and the fraction of merges passing through connectors were compared with modules grown from degree-matched null seed sets.

Mapper used a two-dimensional lens (first metric-MDS coordinate and *k*-nearest-neighbor density), a rank-based cover of equal-count cells (10 per axis, overlap 0.25), and one average-linkage cluster per cell. These settings were fixed once, on the 75th-percentile sets, by a tuning rule declared before the final run and applied jointly to all four diseases: minimize the size of the largest nerve node while keeping node membership heterogeneous. The same setting was then applied unchanged to the 90th-percentile and median sets. Pathway enrichment, *OTS*–*TDA*F correlation, and *DT* recovery were computed as in Texts S1.1 and S1.4.

Seeds outside the seed *LCC* (distal seeds) were classified by their shortest-path hop distance to it within the module. For each nerve protein we computed the proximate co-member share: the fraction of its node co-members that are seed-*LCC* (proximate) seeds. Recruitment beyond distance was tested by comparing distal seeds with non-seed connectors at the same hop distance, permuting the seed/connector label within hop strata (2,000 permutations, two-sided).

Finite *H_0_* bar lengths were fitted by maximum likelihood to the six families of Text S1.3 (exponential, *q*-exponential, lognormal, Weibull, gamma, and Pareto) and compared by AIC. Because the *q*-exponential search is bounded at *q* < 2, the unbounded tail index *q* *= 1 + 1/c* was also obtained from the Lomax shape *c*. Observed values were compared with three null families: degree-matched random seed sets (200), degree-preserving rewired modules (100), and modules with permuted edge weights (100). Fits were repeated after removing bars at the minimum-weight floor, and separately for bars attributed to proximate and non-proximate proteins. *H_1_* bars were fitted in the same way and referred to the same three null families, recomputing *H_1_* persistence for each null replicate on the metric used to build it (the cPPI shortest-path metric for random protein sets; the module graph’s own metric for rewired and weight-permuted modules, with the observed module also recomputed on that metric as the matching reference). For the two longest-lived *H_1_* bars of each module, a representative cycle was extracted: the bar’s birth edge was taken from its cocycle, the loop was closed by the shortest path among Rips edges no longer than the birth value that avoids the cocycle (so the cycle meets the cocycle exactly once and represents the bar’s class), and each Rips edge was expanded into its cPPI shortest path. Every other *H_1_* bar was treated in the same way to compare the Mapper nodes spanned by long- and short-lived loops.

Text S2. Network Growth and Disease-Module Detectability

Let *G_n_* = (*V_n_*, *E_n_*) be the background interactome with *n* = |*V_n_*|, degree sequence {*K_i_*}, and degree distribution *P*(*K* = *k*) = *p_k_*. The topology is summarized by the moments and generating functions of the degree and excess-degree distributions: μ_1_ = E[*K*], μ_2_ = E[*K*^2^], *G*_0_(*x*) = Σ*_k_* *p_k_x^k^*, and *G*_1_(*x*) = *G*_0_′(*x*)/*G*_0_′(1) = Σ*_k_* (*kp_k_*/μ_1_)*x^k^*^−1^. Let *V_m_* ⊆ *V_n_* be a disease protein set with |*V_m_*| = *m*, and *G_m_*[*V_m_*] its induced subgraph. Define *S*(*V_m_*) as the size of the *LCC* of *G_m_*[*V_m_*]. A standard *LCC* significance test generates null sets *V_m_*^(^*^b^*^)^ of size *m* by random sampling, computes *S*(*V_m_*^(^*^b^*^)^), estimates E_0_[*S*] and Var_0_(*S*), and reports

$$z=\frac{S_{\mathrm{obs}}-E_{0}\left[ S \right]}{\sqrt{\mathrm{Var}_{0}\left( S \right)}} \left( S13 \right)$$

We ask how this *z*-score behaves as the interactome evolves in size, density, and annotation bias. Assume the graph is sparse and locally tree-like for a configuration-model approximation, and define

$$q\equiv\frac{m-1}{n-1}\approx\frac{m}{n} \left( S14 \right)$$

as the probability that a neighbor of a chosen node lies in a uniformly sampled set of size *m*. (This *q* is a sampling fraction and is unrelated to the Tsallis index.) Choosing *m* nodes at random and examining the induced subgraph, a node of global degree *K* has internal degree *D* | *K* ∼ Binomial(*K*, *q*), a thinned version of the global degree. Because *E[x^D^ | K = k] = Σ_d_ C(k, d)(qx)^d^(1 − q)^k−d^ = (1 − q + qx)^k^*, averaging over *K* gives the generating function of the induced-subgraph degree,

$$F_{0}\left( x \right)=\sum_{k} p_{k}\left( 1-q+qx \right)^{k}=G_{0}\left( 1-q+qx \right) \left( S15 \right)$$

and, similarly, *F_1_(x) = G_1_(1 − q + qx)*. The induced subgraph is therefore itself a configuration-model-type sparse random graph with a thinned degree law. Its excess branching factor is

$$\lambda_{0}\equiv F_{1}'\left( 1 \right)=q G_{1}'\left( 1 \right)=q \frac{E\left[ K\left( K-1 \right) \right]}{E\left[ K \right]}=q \frac{\mu_{2}-\mu_{1}}{\mu_{1}} \left( S16 \right)$$

a rescaling of the background branching factor; a giant component exists if λ_0_ > 1. If *u*_0_ is the extinction probability, *u_0_ = F_1_(u_0_) = G_1_(1 − q + qu_0_)*, the giant-component fraction under the null is

$$\rho_{0}=1-F_{0}\left( u_{0} \right)=1-G_{0}\left( 1-q+qu_{0} \right) \left( S17 \right)$$

For large *m*, away from criticality, *S = ρ_0_m + O_p_(√m)*, so that *E_0_[S] = ρ_0_m + o(m)* and *Var_0_(S) = σ_0_^2^m + o(m)*; the null standard deviation scales as σ_0_√*m*. If the observed induced subgraph has effective branching factor λ_1_ and giant-component fraction ρ_1_, so that *S_obs_ = ρ_1_m + O_p_(√m)*, then

$$z\approx\frac{\rho_{1}m-\rho_{0}m}{\sigma_{0}\sqrt{m}}=\sqrt{m} \frac{\rho_{1}-\rho_{0}}{\sigma_{0}} \left( S18 \right)$$

Assuming that the observed module differs only slightly from the null, *λ_1_ = λ_0_ + Δ_m_*, and because ρ(λ) is smooth away from criticality, *ρ_1_ − ρ_0_ = ρ′(λ_0_)Δ_m_ + o(Δ_m_)*, so that

$$z\approx\sqrt{m} \frac{\rho'\left( \lambda_{0} \right)}{\sigma_{0}} \Delta_{m} \left( S19 \right)$$

The test therefore has power tending to 1 for a broad class of very small effects whenever √*m* Δ*_m_* → ∞. If Δ*_m_* ≫ *m*^−1/2^, *z* → ∞ and power → 1; if Δ*_m_* ≍ *m*^−1/2^, the test has nontrivial asymptotic power; and if Δ*_m_* ≪ *m*^−1/2^, it is asymptotically powerless. We define the detectability threshold (lower values are more readily detectable)

$$\Delta_{m}^{t}=m^{-1/2} \frac{\sigma_{0}}{\rho'\left( \lambda_{0} \right)} \left( S20 \right)$$

with a generic sample-size component *m*^−1/2^ and a topology-dependent component σ_0_/ρ′(λ_0_), where ρ′(λ_0_) is the derivative of the giant-component fraction with respect to the branching factor and σ_0_ the asymptotic null standard deviation per node. Increasing network size alone would be expected to improve detectability, but a concurrent increase in connectivity can worsen it, particularly as connectivity approaches the complete-graph limit. Interactome expansion can, therefore, affect the detectability of modules of the same size (Fig. S1).

For an observed set whose global degree distribution differs from the background, the internal branching factor is approximately *λ_1_ = q(μ_2,S_ − μ_1,S_)/μ_1,S_ + r_m_*, where *μ_1,S_* and *μ_2,S_* are the first two moments of the global degrees restricted to the observed set and *r_m_* captures residual connectivity beyond degree. Hence

$$\Delta_{m}=q\left[ \frac{\mu_{2,S}-\mu_{1,S}}{\mu_{1,S}}-\frac{\mu_{2}-\mu_{1}}{\mu_{1}} \right]+r_{m} \left( S21 \right)$$

comprising a degree-composition term and a residual biological clustering term *r_m_*. Under uniform node sampling, the degree-composition term is usually nonzero because disease genes are not degree-neutral; the test can therefore become significant simply because the observed nodes are more connected globally, not because the module is unusually cohesive. This is one reason the main-text analyses use degree-matched null sets.

Text S3. *LCC* Expansion (*HLA* set) and the Relationship Between Proximity-Based and *TDA*-Based Module Selection

**Candidate metrics for *LCC* expansion.** As a first approach to improving *DM* detection and inclusivity, one can expand the *LCC* with bridged modules that are sufficiently proximate but do not meet standard criteria for inclusion in the *LCC*. Several candidate traditional network features (*TNFs*) can be used to decide whether a module *M* (*n_M_* ≥ 2) outside the *LCC* should be included in an augmented or anchored *LCC* (*aLCC*).

*Augmented commute-time centrality.* We assess the average commute time (*CT*; the mean number of steps taken by a random walker from a starting node to a target node and back) for module *M*’s nodes to the *LCC*. If this is short relative to the internal *M* average commute time, *M* is considered functionally integrated and is included if

$$\frac{\langle CT_{i,j}\rangle_{i\in M, j\in LCC}}{\langle CT_{i,j}\rangle_{i,j\in M}}<\delta\left( S22 \right)$$

*Information-flow capacity (total current flow).* We calculate the total effective flow from *M* to the *LCC* under unit potential difference by solving Laplace’s equation with the *LCC* as ground and *M* as source:

$$I_{M\to LCC}=\sum_{i\in M} \sum_{j\in LCC} w_{i,j} \left( S23 \right)$$

where *w_i,j_* is the conductance from *i* to *j*. High total conductance suggests that *M* be integrated into the a*LCC*.

*Network entropy.* The Shannon–Gibbs network entropy is a measure of structural heterogeneity based on nodal degree *k* or on node-level normalized edge weights. In the degree case,

$$S_{\deg}=-\sum_{k} p\left( k \right)\log p\left( k \right) \left( S24 \right)$$

where *p*(*k*) is the probability that a randomly chosen node has degree *k*; for edge weights, the normalized weight *p_ij_* replaces *p*(*k*).

*Spectral embedding similarity.* We determine the cosine similarity between the leading Laplacian eigenvectors of the *LCC* and of *LCC +* *M*, *U_LCC_* and *U_LCC_*_+_*_M_*:

$$A=\frac{1}{\left| I \right|}\sum_{i} \cos\left( U_{LCC}\left[ i \right], U_{LCC+M}\left[ i \right] \right) \left( S25 \right)$$

where *I* indexes nodes common to both embeddings and each node embedding is *L*_2_-normalized. If *M* shares global structure with the *LCC*, *A* → 1 and *M* should be included.

Because each parameter captures different features of the data and none alone correlated consistently with clinically relevant features, we defined a composite score to rank-order the non-*LCC* modules:

$$CS=\alpha\left( \frac{1}{\langle CT\rangle_{M,LCC}/\langle CT\rangle_{M}} \right)+\beta I\left( M \right)+\gamma H+\delta A \left( S26 \right)$$

where *α*, *β*, *γ*, and *δ* are either uniformly weighted (0.25 each) or IQR-normalized. One computes *CS* for each *M*, rank-orders all modules, and sets a threshold for inclusion in the *aLCC*. As noted in the main text, this composite proximity score did not recover non-*LCC* drug targets.

**Proximity/*LCC*-based versus *TDA*-only module selection.** Let *V* be the network nodes and *S* ⊂ *V* the seed set. A conventional disease-module method selects *M* ⊂ *V* by optimizing

$$J_{LCC}\left( M \right)=\alpha\Phi_{\mathrm{prox}}\left( M;S \right)+\beta\Phi_{\mathrm{conn}}\left( M \right)-\gamma\left| M \right| \left( S27 \right)$$

where Φ_prox_ rewards proximity to seeds, Φ_conn_ rewards connectedness (favoring the *LCC*), and |*M*| is a size penalty. In a *TDA*-augmented framework, *TDAFs* enter as auxiliary corrections:

$$J_{\mathrm{hybrid}}\left( M \right)=\alpha\Phi_{\mathrm{prox}}\left( M;S \right)+\beta\Phi_{\mathrm{conn}}\left( M \right)+\delta\Phi_{TDA}\left( M \right)-\gamma\left| M \right| \left( S28 \right)$$

with *δ* small relative to the dominant terms. If the optimum remains controlled by the first two terms, then *M*_hybrid_ ≈ *M_LCC_* and *TDA* only perturbs the boundary, which explains why adding *TDAFs* to an *LCC*-centered criterion may fail to improve *DT* capture. Alternatively, the module may be defined by *TDAFs* alone,

$$J_{TDA\text{-}\mathrm{only}}\left( M \right)=\sum_{l} w_{l} {TDAF}_{l}\left( M \right)-\gamma\left| M \right|, M_{TDA}=arg\max_{M}J_{TDA\text{-}\mathrm{only}}\left( M \right) \left( S29 \right)$$

rather than as a perturbation of the proximity solution. To quantify performance, we define *DT* yield *Y(M) = |M ∩ DT|/|DT|*, precision *P(M) = |M ∩ DT|/|M|*, and *F_1_(M) = 2P(M)Y(M)/[P(M) + Y(M)]*. The empirical finding in the conventional analysis was

$$F_{1}\left( M_{\mathrm{hybrid}} \right)\approx F_{1}\left( M_{LCC} \right) \text{but} F_{1}\left( M_{TDA} \right)>F_{1}\left( M_{LCC} \right) \left( S30 \right)$$

Equivalently, the hybrid method is a constrained optimization over modules near the seed-connected *LCC*, *M*_hybrid_ = arg max*_M_*_∈𝒞_*_LCC_* *J*_hybrid_(*M*), whereas the *TDA*-only method optimizes over a larger feasible set. Even if *Φ_TDA_* is informative, it cannot help in the hybrid method if the optimum lies outside 𝒞*_LCC_*, i.e., if max*_M_*_∈𝒞_*_LCC_* *Φ_TDA_(M) < max_M_ Φ_TDA_(M)*.

Text S4. Nonadditive Statistics of Persistence in the Conventional Modules

***H_0_* persistence.** The *q*-exponential was preferred over the exponential in all four modules: LRT *P* = 3.3 × 10^−22^ in asthma (*n* = 783 bars), 1.3 × 10^−5^ in PAH (*n* = 284), 4.2 × 10^−42^ in COPD (*n* = 350), and 1.6 × 10^−25^ in CAD (*n* = 749); all Holm-adjusted *P* ≤ 1.3 × 10^−5^. The corresponding estimates were *q̂* = 1.14 (95% profile CI 1.10 to 1.19), 1.10 (1.05 to 1.16), 1.29 (1.23 to 1.36), and 1.15 (1.11 to 1.20); no interval includes *q* = 1 (Fig. S5*B*). Among the six candidate families, the *q*-exponential was AIC-preferred in asthma, PAH, and COPD, with a Weibull distribution within ΔAIC ≈ 3 in asthma; in CAD, a gamma distribution was preferred and the *q*-exponential trailed by ΔAIC ≈ 60. The exponential was disfavored in every module (ΔAIC ≈ 17 to 180) (Fig. S5*D*, left).

These fits should be read with the shape of the data in view (Fig. S5*A*). On *q*-logarithmic axes, most H_0_ bars terminate below ≈ 8 filtration units, and a small, separate cluster persists to near the top of the filtration (≈ 75 to 90 units). Neither the exponential nor the *q*-exponential describes this two-part structure; the *q*-exponential is favored because its heavier tail accommodates the separated upper cluster.

**Disease modules versus random protein sets.** Size- and degree-matched random protein sets yielded *q̂* centered at ≈ 1.57 to 1.61, above every disease module (Δ*q* = −0.43 in asthma, −0.51 in PAH, −0.31 in COPD, and −0.42 in CAD; empirical *P* = 0.005 in each, the smallest attainable with 200 draws) (Fig. S5*C*). Within-module nulls localize the effect: permuting edge weights on fixed module topology reproduced the observed *q̂* in all four diseases, whereas rewiring the module graph shifted *q̂* modestly toward 1 in most replicates (least in PAH) and produced a minority of degenerate fits well below 1 (Fig. S5*D*, right). *q̂* thus depends on how the module is wired rather than on which edges carry which weights. Disease modules show more homogeneous component persistence (fewer isolated, long-lived components) than random protein sets of the same size and degree. Because disease proteins are more densely interconnected than random proteins, which is the property the *LCC* itself exploits, part of this contrast restates connectivity in the language of persistence.

**Robustness of the *H_0_* estimate.** Under the declared map, *q̂* changed by less than 0.05 in every module when the shortest 10% or 25% of bars were excluded, and remained significant at a 50% cutoff in asthma, COPD, and CAD. PAH, the smallest module (284 bars), lost significance at the 50% cutoff (*q̂* = 0.50) (Fig. S6). Because the lower cutoff removes short bars only, it does not test the influence of the cluster of long-lived components near the top of the filtration.

***H_1_* persistence.** Loops gave no consistent signal (Fig. S7). The *q*-exponential improved on the exponential in asthma (*n* = 144; *P* = 2.8 × 10^−4^, Holm 0.0011), COPD (*n* = 65; *P* = 0.0018, Holm 0.0054), and CAD (*n* = 172; *P* = 0.024, Holm 0.048), but not in PAH (*n* = 66; *P* = 0.65). Only in asthma (*q̂* = 1.33) did the profile interval clearly exclude 1; the CAD interval did so narrowly (*q̂* ≈ 1.2), the PAH estimate lay below 1 (*q̂* ≈ 0.91), and the COPD fit was degenerate (*q̂* ≈ −1.4) on a bar distribution with almost no spread. *H_1_* lifetimes accumulated at the upper end of the filtration in asthma and CAD, the AIC-preferred family differed across diseases (Weibull, exponential, *q*-exponential, and gamma for asthma, PAH, COPD, and CAD, respectively), and *q̂* was unstable under lower cutoffs, reaching the boundary of the search range (*q* = −2) in asthma and COPD.

**Dependence on the path-length map.** Under *l* = 1/*w*, *H_0_* *q̂* rose to 1.67 to 1.74 in all four modules and remained significant (Fig. S8). Rewired and weight-permuted modules returned the same *q̂* as the observed module, random protein sets overlapped it, the *q*-exponential was not AIC-preferred in any disease (ΔAIC ≈ 70 to 350, with a Pareto form preferred throughout), and *q̂* decreased to 1.28 to 1.63 when the shortest half of the bars was excluded. Because 1/*w* maps weak edges to very large distances, the tail of the bar distribution under this mapping is set largely by the edge-weight distribution itself, which both within-module nulls preserve. We therefore report the declared mapping *l* = −log(*w*/*w*_max_), under which the estimate is stable and responds to module wiring, and regard the magnitude of *q̂* as conditional on that choice.

**Summary.** Under the declared filtration, *H_0_* persistence in all four conventional modules has a heavier-than-exponential tail (*q̂* = 1.10 to 1.29, every interval excluding 1) and is more homogeneous than in matched random protein sets. Here *q̂* is the shape parameter of a fitted survival function; the *q*-exponential is the distribution that maximizes (nonadditive) entropy under escort-mean constraints (5). As described in the main text and Text S9, this *H_0_* result was not reproduced in the set-first construction.

**Mean-field model.** Mean-field iteration of the phenomenological graph model (Text S1.3) converged for all four diseases (Table S3). *β** fell on the same grid point (0.949) in asthma, COPD, and CAD, suggesting that it reflects the scale of the coupling matrix more than disease-specific organization.

Text S5. Contribution of Endotype Proteins to Manifold Structure

We removed seed proteins shared with three endotypes common to many diseases: inflammation, thrombosis, and fibrosis. The control in each case removes a degree-matched set of proteins. For inflammation, the asthma nerve was less disturbed by endotype removal than by random removal (−0.083, *z* = −2.7); PAH (+0.034) and CAD (+0.016) were weakly so in the expected direction. The endotype overlaps 32 to 41% of each module, so its removal perturbs every module substantially. Fig. S2 illustrates the effect of removing inflammation proteins from each disease module on Mapper representations and on drug-target disposition, and Fig. S3 shows the corresponding effect of removing fibrosis and thrombosis proteins.

The distribution of drug targets among the endotype submodules for each disease, with appropriate controls, is summarized in Fig. S4. In most cases, there is significant enrichment or a trend toward enrichment for each endotype, consistent with the view that drugs for many common, complex diseases target mediators of common responses to primary disease drivers rather than the drivers themselves. That more shared endotype pathways were not identified (main text) may reflect the large size of the endotype protein sets and their inclusion of many different pathways that yield convergent endophenotypes; further work will likely need to examine subdomains within these endotype modules, as has been done for autoimmunity (7).

Text S6. Diffusion Recovery of Drug Targets Beyond the *LCC*

The composite proximity score (Text S3) does not recover non-*LCC DTs*, leaving open whether they are recoverable at all. A diffusion metric over the full interactome recovers them for the two seed-dominant modules (asthma and PAH) but not for the distributed one (CAD), and does so most strongly using unweighted topology. For PAH, the 88 *DTs* outside the *LCC* were ranked above the non-target background at every conductance setting, with recovery increasing monotonically as interaction weights were removed: AUROC rose from 0.58 under physical weighting (*γ = 1*) to 0.69 on the unweighted topology (*γ = 0*; Mann–Whitney *P* < 0.0001), and held-out targets were renominated at a median percentile of 0.75. Asthma followed the same trajectory from a lower baseline. Its 26 outside-*LCC* targets were indistinguishable from background under physical weighting (AUROC 0.51, *P* = 0.42) but became significant as weights were removed, reaching AUROC 0.66 (*P* = 0.002) at γ = 0. CAD behaved oppositely: its 35 outside-*LCC* targets were never recovered, and compression drove them below chance (AUROC 0.52 at *γ = 1* to 0.46 at γ = 0).

Because outside-*LCC* targets are rare, AUROC alone overstates practical utility. At *γ = 0*, the PAH top-decile target rate was 0.0149 against a baseline rate of 0.0054, a 2.7-fold enrichment but still approximately 1.5% positive within the selected region, and the asthma top-decile enrichment was 1.15-fold despite an AUROC of 0.66. We, therefore, report precision–recall curves, held-out average precision, top-*k* precision, lift at realistic shortlist sizes, and prevalence alongside AUROC and degree-matched nulls.

Two features of this result are notable. First, that recovery is maximized at *γ = 0* suggests that the peripheral signal is carried by network topology rather than by interaction strength; in these modules, the biophysical edge weighting appears to obscure peripheral targets by concentrating diffusion on a few high-weight edges. Second, the split between the recoverable modules (asthma and PAH) and the unrecoverable one (CAD) follows the distinction between seed-dominant modules, whose signal concentrates in a few dominant features and which, therefore, benefit from down-weighting the bulk, and the distributed module, which carries information in its mid-weight features and is degraded by the same operation.

Text S7. Comparison of Mapper with Conventional Community Detection

Despite its limitations, the *LCC* is a graph on which ordinary community detection, diffusion clustering, and pathway-informed partitions can be assessed. The relevant question is therefore not whether the *LCC* has substructure, but whether the Mapper nerve recovers better substructure than conventional methods applied to the same proteins. At matched cluster-size distribution and matched coverage, with baselines expanded to Mapper’s mean cluster multiplicity and every method additionally scored against degree- and strength-preserving graph nulls, Mapper’s enriched-cluster fraction was below that of every baseline (Leiden, Louvain, spectral clustering, and *k*-hop neighborhoods) in all four diseases (Fig. S10). The deficit persisted after stratification by cluster size, restriction to common size support, and size-matched pair analysis (data not shown). Note that we did not apply *TDA* and Mapper with the expectation that they would outperform community detection; their potential value lies in combining a functional partition with persistence descriptors and with distant disease proteins in a single framework.

**Text S8. Null Models for Module Detection and Mapper Nerve Statistics**

**Rationale.** The claim that the Mapper nerve resolves a disease module into units requires a null against which “resolves” is measured, and the choice of null decides what the comparison can mean. A gene-set null draws a fresh protein set and rebuilds the whole construction; it asks whether the observed proteins are special. Applied to a *constructed* module that comparison is confounded, because the greedy search of the *HLA* analysis optimizes an objective containing component count and cycle rank, so connectivity is a target of the selection while the null replicates underwent no such selection. A graph null instead holds the protein set fixed and perturbs the wiring; it is not confounded in that way, and degree-preserving rewiring additionally fixes the within-module degree sequence, so no part of the contrast can arise from the size-and-connectivity optimization. The price is symmetrical: a conditional null is blind to whatever lives in the quantity it conditions on. We report both families and read them accordingly.

**Construction of the nulls.** Degree-matched sets were drawn by binning interactome proteins on log degree into quantile bins, merging bins to a minimum occupancy of 20, and sampling within bins without replacement; strength-matched sets used weighted degree, which matters because the Mapper lens is computed on weighted shortest-path distances. Rewired modules were generated by double-edge swaps numbering ten times the edge count, preserving the degree sequence exactly; because swaps create edges with no weight of their own, the module’s weight multiset was permuted onto the rewired edge set, so weighted degree is preserved only in expectation. Weight-permuted modules retain the topology exactly and permute the weight multiset across the existing edges, which isolates the contribution of the weights. Every replicate was scored through the same code path as the observed module, including the Mapper cover, so the families are on one scale.

**Statistics and degeneracy.** At the protein level we recorded *LCC* size, component count, cycle rank (*b*_1_ = *e* − *v* + *c*) and weighted Louvain modularity; at the nerve level, node count, nerve *LCC*, nerve cycle rank, nerve modularity and mean protein multiplicity (the mean number of nodes containing each covered protein). Degeneracies were declared in advance and suppressed rather than reported as zeros: a weight permutation cannot move an unweighted statistic, so *LCC* size, component count and cycle rank are identical in every replicate of that null, and under rewiring *e* and *v* are fixed, so cycle rank varies only through component count. Nerve node count was *not* treated as weight-blind: because the lens runs on weighted distances, permuting weights moves the lens and alters cell occupancy, and the statistic was observed to vary under both graph nulls. Any statistic with zero variance across replicates was flagged and withheld. Monte Carlo *P* values are reported in both tails, with a floor of 1/(*n* + 1): 0.002 at 500 replicates, 0.010 at 100.

**Results: protein level.** Seed sets localized strongly and uniformly (Table S4): 94 to 98% of seeds in a single component against degree-matched expectations of a quarter to a half, giving *z* = 10.2 to 16.6 on *LCC* size and −12.7 to −18.1 on component count, with empirical *P* at the floor throughout. Strength matching, a stricter control, gave uniformly smaller values (8.2 to 12.9). The module arm reproduced the seed arm to within 0.5 *z* in every disease, which is the quantitative form of Table 1’s observation that the greedy search retained one connector per disease: for the *HLA* analysis the circularity concern is real in principle and negligible in practice.

Modularity ran the other way. Observed weighted modularity lay below that of degree-preserving rewirings in every disease and both arms (*z* = -12.4 to -4.3; *P* = 0.002), and weight permutation gave almost identical values (-12.1 to -4.4). Connectivity under rewiring was also slightly adverse: the observed seed subgraph was marginally *more* fragmented than its own rewirings in all four diseases. Random wiring at the same degrees would join these proteins almost completely; the real interactome strands a handful of small components. This is consistent with, not contrary to, the gene-set result: that null detects that disease proteins have many within-set partners, and the rewired null conditions on exactly that quantity, so it can only report whether anything further is present. Beyond the internal degree sequence, the protein-level subgraph shows no additional community structure, and slightly less than chance.

**Results: nerve level.** The nerve behaves in the opposite direction, consistently, and under both graph nulls (Table S5). Against degree-preserving rewiring the observed nerve had fewer nodes, a smaller nerve *LCC*, lower cycle rank and lower mean multiplicity, and higher nerve modularity, in all eight disease–arm combinations for each of the five statistics. Under weight permutation nerve *LCC*, modularity and mean multiplicity again shared their sign across all eight, and node count and cycle rank in seven of eight. Of the 40 nerve comparisons, 24 reached *P* ≤ 0.05 against rewiring and 23 against weight permutation, but only 8 against random protein sets: the nerve’s distinctiveness is a property of how the proteins are wired, not of which proteins they are. Asthma, PAH and CAD each reached significance on four or five statistics in at least one arm; COPD, the smallest module at 352 proteins, reached none under rewiring, though its point estimates share the sign of the other three throughout and two of its weight-permuted comparisons do reach the threshold. We regard it as underpowered rather than discordant.

**Interpretation.** Two results follow. The first is a sign reversal between the two levels of description, present in 8 of 8 combinations under both graph nulls. As an interactome subgraph the module is less community-structured than a degree-matched random wiring of itself: it behaves as one hub-dominated, undifferentiated block, which is what the connected-component definition reports and all it can report. As a Mapper nerve over the same proteins and the same interactions it is more community-structured than the nerves of those same rewirings. The resolution gain is therefore not an artifact of the cover, applied identically to observed and null replicates; nor of the protein set, which the graph nulls hold fixed; nor of the module construction, which acts on no nerve quantity — neither the *HLA* greedy objective (component count and cycle rank of the module graph) nor the *ELI* assembly (shortest paths realizing *H*_0_ merges) contains any nerve statistic. These quantities are measured rather than optimized, which is what makes this the appropriate place to test the resolution claim.

The second is that the two graph nulls agree. Across the 40 nerve comparisons the rewired and weight-permuted *z* values correlate at *r* = 0.86 and share their sign in 38 of 40, with comparable magnitudes; at the protein level the two modularity columns of Table S4 agree to within 1.0 *z* in every disease. Because weight permutation holds the topology exactly fixed, this locates the effect in the arrangement of interaction weights rather than in the pattern of interaction. The same conclusion follows independently from the loop analysis, where placing a module’s own weights on randomly chosen edges of the same graph produced three to seven times as many loops. Three analyses — protein-level modularity, nerve structure, and *H*_1_ persistence — therefore converge on the weighting of interactions as the organizing feature of these modules, which is also the feature that a binary interactome discards.

**Limitations.** Three. First, 100 replicates put the attainable *P* floor at 0.010, so several results sit at the floor and their exact values should not be read as estimates. Second, *cPPI* edge weights span nine orders of magnitude (9.6 × 10^−10^ to 1.04, median 0.007), so weighted modularity is determined largely by a small minority of heavy edges and weighted Louvain is correspondingly unstable; given that the weight arrangement is where we locate the effect, an unweighted replication is the natural control and has not yet been performed. Third, the rewired null is conditional on the within-module degree sequence and is therefore silent about any structure that sequence already encodes.

Text S9. Detailed Results of the *ELI* Analysis

**Relation to the conventional analysis.** The *HLA*-based analysis used a curated, high-confidence seed set anchored through a precompiled adjacency matrix to the *LCC*, as is characteristic of proximity analyses of *DMs*. Many disease proteins were omitted, including drug targets often remote from the *LCC*. The *ELI*-based analysis, therefore, used expanded, more inclusive disease-protein sets, without anchoring to the *LCC* *a priori*, at three cutoffs: the 90th percentile, the 75th percentile, and the median, the latter two being about 2.1 to 2.3 and 3.9 to 4.6 times larger than the 90th-percentile sets (main text Table 2). The 90th-percentile sets (993, 572, 926, and 881 proteins) come from the same updated neighbor tables as the larger sets and overlap only partly with the seed sets used for the *HLA* analysis ; they contain 483 of 785, 134 of 287, 226 of 352, and 341 of 751 proteins of the *LCC*s for asthma, PAH, COPD, and CAD, respectively.

**The *LCC* across seed densities.** At the 90th percentile, the seed *LCC* holds 73.2%, 88.8%, 79.2%, and 72.1% of seeds (727, 508, 733, and 635 proteins) against 66.2%, 70.0%, 67.4%, and 62.6% for degree-matched random sets of the same size (*z* = 4.6, 10.0, 6.9, and 5.4; empirical *P* = 0.005 in each). At the 75th percentile it holds 89.8%, 89.9%, 90.2%, and 86.6% (*z* = 6.8, 8.7, 7.4, and 6.0), and at the median 93.9%, 93.4%, 95.0%, and 93.0% (*z* = 5.9, 8.0, 7.0, and 6.7; *P* = 0.005 throughout). After one-connector bridging, the *HLA*-derived module contains 99.5 to 99.9% of seeds at every cutoff. The *LCC* fraction thus rises with seed density, as expected from percolation (Text S2), but even the smallest sets lose few proteins once one-connector bridging is allowed. This observation differs from the conventional analysis, in which seed–seed edges were taken from a precompiled interaction (adjacency) matrix derived from the *cPPI* rather than from the all-inclusive seed set without regard for predetermined adjacency. The excess over null is carried mainly by the core tier (score ≥ 0.1). At the 90th percentile, every asthma and CAD seed belongs to the core (*z* = 4.9 and 5.2), and the core-*LCC* *z* is 9.5 and 7.8 in PAH and COPD, respectively; it is 6.6, 9.4, 8.2, and 5.9 at the 75th percentile and 7.9, 9.2, 8.9, and 5.8 at the median. Lower-scoring seeds attach to the core more than expected in PAH and COPD at every cutoff (*z* = 6.3, 9.8, and 12.8 in PAH; 2.2, 4.1, and 10.2 in COPD), and in asthma and CAD at the median (*z* = 5.0 and 5.1), with weaker evidence at the 75th percentile (*z* = 1.7, *P* = 0.05; *z* = 2.1, *P* = 0.02).

**Module and nerve.** *ELI*-derived modules comprise 1,481, 857, 1,386, and 1,327 proteins at the 90th percentile (488, 285, 460, and 446 of them non-seed connectors); 2,845, 1,653, 2,755, and 2,656 at the 75th percentile (628, 448, 621, and 656 connectors); and 4,601, 2,824, 4,918, and 4,659 at the median (718, 552, 702, and 769 connectors). At every cutoff and in every disease, the connector count lies below the 95% range of modules grown from degree-matched null seed sets (null medians 554.5, 359, 518, and 519 at the 90th percentile; 743, 546, 736, and 742.5 at the 75th; 854, 702, 851, and 896 at the median), and a smaller fraction of *H_0_* merges passes through connectors (0.79, 0.80, 0.79, and 0.75 against null 0.88, 0.90, 0.89, and 0.90 at the 90th percentile; 0.65, 0.71, 0.65, and 0.64 against 0.75, 0.83, 0.77, and 0.79 at the 75th; 0.49, 0.54, 0.46, and 0.47 against 0.62, 0.72, 0.59, and 0.64 at the median). Median merge death is lower than null in PAH and CAD at the 90th (*P* = 0.025 and 0.015) and 75th percentiles (*P* = 0.05 and 0.005), and in PAH, COPD, and CAD at the median (*P* = 0.005 each). Each module is essentially one component, the largest holding all but at most 7 proteins. Under the declared Mapper setting, the nerve covers every module protein in 69, 72, 73, and 73 nodes at the 90th percentile; 78, 76, 76, and 77 at the 75th; and 78, 75, 77, and 78 at the median, with no agglomerative node at any cutoff (Fig. S9). The largest node holds 7.9 to 8.5% of module proteins at the 90th percentile (118, 69, 109, and 113 proteins), 7.1 to 8.1% at the 75th, and 7.5 to 8.3% at the median, so a setting chosen at one seed density carries over without retuning to sets about half and twice as large. The share of nerve proteins lying in the anchored *LCC* rises with seed density, from 66.1 to 66.9% (90th percentile) to 72.7 to 77.7% (75th) and 80.2 to 85.6% (median).

**Distal seeds.** There are 266, 64, 193, and 246 distal seeds at the 90th percentile (769 in total); 226, 122, 209, and 268 at the 75th (825); and 237, 150, 209, and 272 at the median (868), and every one enters the nerve. Most lie two hops from the *LCC* seeds (246, 55, 182, and 230 at the 90th percentile), a few lie three to five hops away, and 2, 6, and 16 (90th percentile, 75th percentile, and median) have no path to it within the module. At least 98% of distal seeds share a node with a proximate seed at every cutoff, and they are distributed across the nerve (55, 38, 54, and 60 nodes at the 90th percentile) rather than collected in nodes of their own. Non-seed connectors share nodes with proximate seeds as often (99.8 to 100%). Distal seeds have a higher proximate co-member share than connectors overall (0.51, 0.68, 0.59, and 0.48 against 0.43, 0.53, 0.45, and 0.46 at the 90th percentile; 0.72, 0.70, 0.72, and 0.66 against 0.66, 0.62, 0.64, and 0.62 at the 75th; 0.80, 0.78, 0.83, and 0.79 against 0.76, 0.71, 0.78, and 0.75 at the median). The more informative comparison, with connectors at the same hop distance, is reported in the main text (Fig. 5).

The seeds outside the *LCC* (3, 3, 4, and 4 at the 90th percentile; 6, 4, 3, and 7 at the 75th; 4, 6, 6, and 9 at the median) offer a complementary view. All but one (GPR65, 75th percentile) share a node with *LCC* seeds, and those with no path within the module recur across diseases and cutoffs: UTS2 (all four diseases); SCUBE3 (asthma, PAH, and CAD); SCUBE1 (PAH and CAD, including PAH at the 90th percentile); MMP20 (asthma); UTS2B, CNGB1, and PTGDR2 (COPD); and ABCA4, CBLN1, PRLH, and PRLHR (CAD). Their co-placement with *LCC* seeds reflects the lens coordinates and the one-cluster-per-cell rule rather than network structure.

**Drug targets, coherence, and *OTS*.** The modules contain 46, 30, 22, and 30 *DT*s at the 90th percentile (recall 0.69, 0.30, 0.85, and 0.47); 54, 42, 24, and 47 at the 75th (0.81, 0.42, 0.92, and 0.73); and 57, 53, 26, and 52 at the median (0.85, 0.52, 1.00, and 0.81). Most are *LCC* seeds (34, 25, 18, and 16 at the 90th percentile; 49, 37, 23, and 37 at the 75th; 56, 48, 26, and 48 at the median). Distal seeds contribute a larger share at the 90th percentile (12, 5, 4, and 7 targets, or 17 to 26% of module targets) than at the 75th percentile (5, 5, 1, and 3) or median (1, 5, 0, and 1). Connectors add *DT*s only in CAD (7, 7, and 3 at the three cutoffs), in line with null expectation (null medians 6 to 8). Pathway enrichment is consistent across cutoffs (main text Table 2), against 0.6 to 1.0% in null nerves (*P* = 0.005 in each). At every cutoff, enriched nodes are larger than unenriched ones (median 61 vs. 23, 31.5 vs. 16.5, 58.5 vs. 21, and 62.5 vs. 24 proteins at the 90th percentile; Mann–Whitney *P* ≤ 0.042 across all cutoffs), the reverse of the pattern in the conventional analysis. Node *OTS* and *TDAF* score are weakly correlated or uncorrelated in these modules: *r* = −0.14, 0.16, 0.15, and −0.13 at the 90th percentile (*n* = 22, 21, 16, and 17 nodes); 0.06, −0.03, 0.01, and 0.32 at the 75th (*n* = 32, 29, 18, and 29); and 0.22, 0.03, −0.03, and 0.11 at the median (*n* = 29, 22, 21, and 25). Every protein-overlap cluster-bootstrap 95% CI at the 90th percentile and median includes zero, and the modest CAD correlation at the 75th percentile (Spearman *ρ* = 0.57) is not seen at the other cutoffs (*ρ* = 0.00 and 0.02). The asthma correlation observed in the *HLA*-based analysis is, therefore, not reproduced in the *ELI*-based analyses.

**Statistical mechanics.** The mean-field model converges in every disease at every cutoff, but the heat capacity has no sharply resolved peak: *C_V_* stays within about 1% of its maximum across neighboring grid points. β* decreases as the seed set grows, from 1.013 (asthma, COPD, and CAD) and 0.949 (PAH) at the 90th percentile, to 0.885 in all four diseases at the 75th percentile, and to 0.756 in asthma, PAH, and COPD at the median, with CAD (1.269) the exception. Because *β** falls on the same grid point in three or four diseases at each cutoff and shifts with the size of the spin system, it appears to reflect the scale of the coupling matrix more than disease-specific organization.

***H_0_* lifetimes.** Fitted with the bounded *q*-exponential, *ELI*-based *H_0_* bar lengths return *q̂* = 1.999, the *q* < 2 search limit, in every module, null replicate, and cutoff; the bounded fit, therefore, does not discriminate modules from null. Bar lengths span 3.3 to 3.9 decades (1st to 99th percentile) and are close to lognormal, with nearly symmetric log-lengths (skewness −0.06 to 0.18). The lognormal is AIC-preferred over the *q*-exponential at every cutoff (ΔAIC 184, 37, 128, and 143 at the 90th percentile; 286, 127, 263, and 265 at the 75th; 455, 245, 469, and 492 at the median), and both fit far better than the exponential (ΔAIC 1,156 to 4,170 relative to the lognormal). With the bound removed, the Lomax tail index is *q* = 2.59, 2.38, 2.46, and 2.55 at the 90th percentile; 2.44, 2.42, 2.41, and 2.47 at the 75th; and 2.38, 2.42, 2.38, and 2.42 at the median (shape *c* = 0.63 to 0.73, a tail without a finite mean). It lies above all three null families at every cutoff (null medians 2.03 to 2.21; *P* = 0.005 against random sets and 0.0099 against rewired and weight-permuted modules; main text Fig. 5 *C*, *F*, and *I*). Bars at the minimum-weight floor contribute to the excess (6 to 9.5% of module bars, against 3 to 7% in random nulls). Without them, the excess remains at the 90th percentile (*q* = 2.07 to 2.27; *P* = 0.005 to 0.04) and 75th percentile (*q* = 2.12 to 2.20; *P* = 0.005 to 0.02) and is smaller at the median (*q* = 2.08 to 2.14; *P* = 0.01 to 0.07).

The tail index appears to add little beyond log-scale spread. Module bar lengths have a broader log_10_ distribution than null (SD 0.84 to 0.90, against 0.75 to 0.81 for random sets and 0.71 to 0.76 for rewired modules), and *q* tracks this SD across null replicates (Spearman *ρ* = 0.54 to 0.95 at the 90th percentile, 0.80 to 0.94 at the 75th, and 0.93 to 0.96 at the median). The heavy tail comes mainly from the non-proximate part of each module: bars attributed to non-proximate proteins are short (median 0.05 to 0.09) with *q* = 2.08 to 2.41, whereas those attributed to proximate proteins are longer (median 0.17 to 0.25) with *q* = 1.76 to 1.98. The direction differs from that in the conventional analysis (Text S4): under the *ELI* construction, modules are more heterogeneous than null rather than more homogeneous.

***H_1_* lifetimes.** *H_1_* bars are the case in which a *q*-exponential with *q* inside the bounded range is both identifiable and, in most modules, preferred, and the result becomes more consistent as seed density increases. At the 90th percentile, *q̂* = 1.45 (95% CI 1.29 to 1.67) and 1.33 (1.17 to 1.54) in asthma and COPD, AIC-preferred over the lognormal by 11.8 and 6.8; PAH *H_1_* bars are exponential (*q̂* = 1.02, 0.84 to 1.26), and in CAD the lognormal, *q*-exponential, and exponential fit about equally well (ΔAIC ≤ 2.0; *q̂* = 1.11, 0.98 to 1.30). At the 75th percentile, *q̂* = 1.46 (1.32 to 1.64), 1.47 (1.34 to 1.65), and 1.24 (1.14 to 1.39) in asthma, COPD, and CAD, AIC-preferred over the next-best family by 42.8, 17.7, and 29.0, while PAH *H_1_* bars remain exponential (*q̂* = 1.02, 0.88 to 1.20). At the median, the *q*-exponential is preferred in all four diseases: *q̂* = 1.44 (1.33 to 1.59), 1.36 (1.24 to 1.51), 1.51 (1.39 to 1.66), and 1.51 (1.39 to 1.67) (superstatistics framework, (8)), ahead of the lognormal by ΔAIC 53.8, 5.2, 50.1, and 37.3. The number of *H_1_* bars also grows with seed density (102 to 143 at the 90th percentile, 172 to 239 at the 75th, and 264 to 379 at the median).

***H_1_* against null ensembles.** We referred *H_1_* to the same three null families used for H_0_ (40 random protein sets and 20 rewired and 20 weight-permuted modules per disease at the 90th and 75th percentiles; 18, 18, and 17 to 18 at the median), and to the module recomputed on the metric of its own graph, which is the metric on which the rewired and weight-permuted nulls are built. That reference reproduces the module’s loops closely (105 to 379 loops against 102 to 379). On the cPPI metric, the module’s *H_1_* tail exceeded the rewired and weight-permuted nulls in 22 of 24 comparisons; the exceptions are PAH at the 90th and 75th percentiles against weight permutation (*q̂* = 1.02 against maxima of 1.14 and 1.10). The tail index does not separate disease modules from random protein sets (the observed value lies within their distribution; one-sided *P* = 0.46 to 0.89). Unlike *H_0_*, the *H_1_* index is only weakly related to log-scale spread within the module-graph nulls (Spearman *ρ* = −0.29 to 0.47). These null diagrams were computed outside the pipeline, by reproducing its module filtration (all twelve observed *H_1_* diagrams matched to machine precision) and its null generators (median *H_0_* bar length and floor fraction matched the pipeline’s nulls, checked on PAH at the median cutoff).

**Long-lived loops.** Lifetimes of the loops shown in main text Fig. 7 were 3.65 for the asthma chemokine loop, 4.32 for the COPD CYP2A loop, 1.17 for the PAH NADPH oxidase loop, and 0.94 and 0.50 for the CAD NPY/PYY/NPY5R and CYP2C loops. The second asthma loop joins the GDNF-family ligands and receptors (GDNF, NRTN, GFRA2, RET). Interaction weights on the weak side of these loops were 0.002 to 0.16, and the hub proteins closing them had weights ≈ 1.0. The NAD(P)H oxidase loop appears in PAH at the median and in asthma and COPD at the 75th percentile. At the median cutoff, every seed on these loops lies in the seed *LCC*; none is a distal seed and none is a known drug target. At the 90th percentile, the longest asthma loop is again the CCR2–CCR3 chemokine loop (lifetime 3.65, here closing through CXCL10 and CXCR4), whereas the longest loops of the other three modules are short (lifetimes 0.07 to 0.21).

**Node-level nonadditive *q*-entropy.** At the node level, nonadditive *q*-entropy adds little information in these larger disease-protein sets. Node entropy rankings are identical across the *q* grid at all three cutoffs (Spearman *ρ* = 1.0), and AUPRC varies by less than 0.011 across *q*. The module-landscape *q* sweep ends at the grid limits in every disease. The most robust *q*-exponential description outside persistent homology is that of the genome-wide *OTS* distributions (*q*_stat_ = 1.57, 1.37, 1.51, and 1.67; Kolmogorov–Smirnov statistic 0.08 to 0.10), which do not depend on the seed set. The *q* that maximizes AUPRC does depend on it (0.9 to 3.6 at the 90th percentile, 3.4 to 8.0 at the 75th, and 1.6 to 5.4 at the median) and shows no clear relation to *q*_stat_.

Supplementary Figures

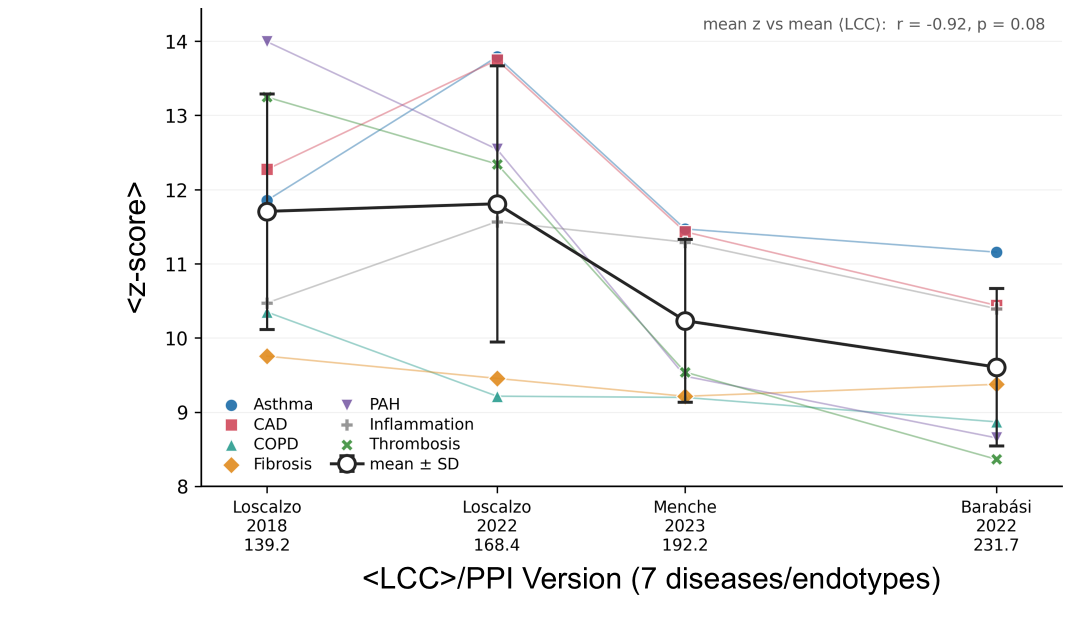

**Fig. S1.** Disease-module detectability across interactome releases. Module-detection *z*-score versus mean *LCC* size for seven disease and endotype seed sets across four interactome versions (2016–2024). The *z*-score tends to fall as the *LCC* grows (linear fit *r* = −0.92; two-tailed *P* = 0.08).

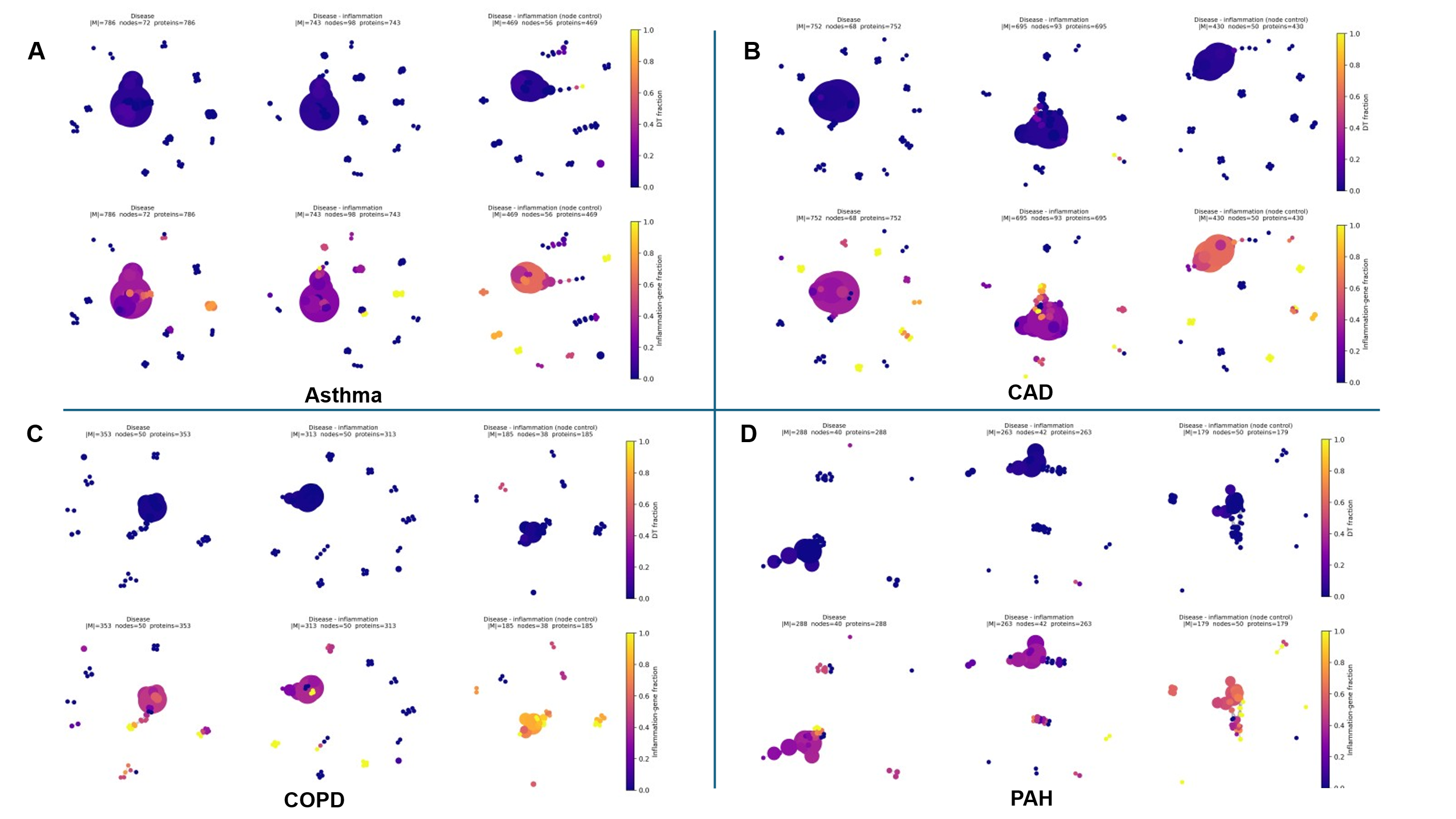

**Fig. S2.** Effect of inflammatory endotype proteins on disease manifold structure. (*A*–*D*) Mapper representations of the four diseases after removal of inflammatory endotype proteins versus degree-preserving random removal: effect on drug-target fraction (upper rows) and on Mapper structure and the distribution of inflammation proteins among nerve nodes (lower rows). In each case, Mapper topology is largely preserved and compares favorably with random node removal.

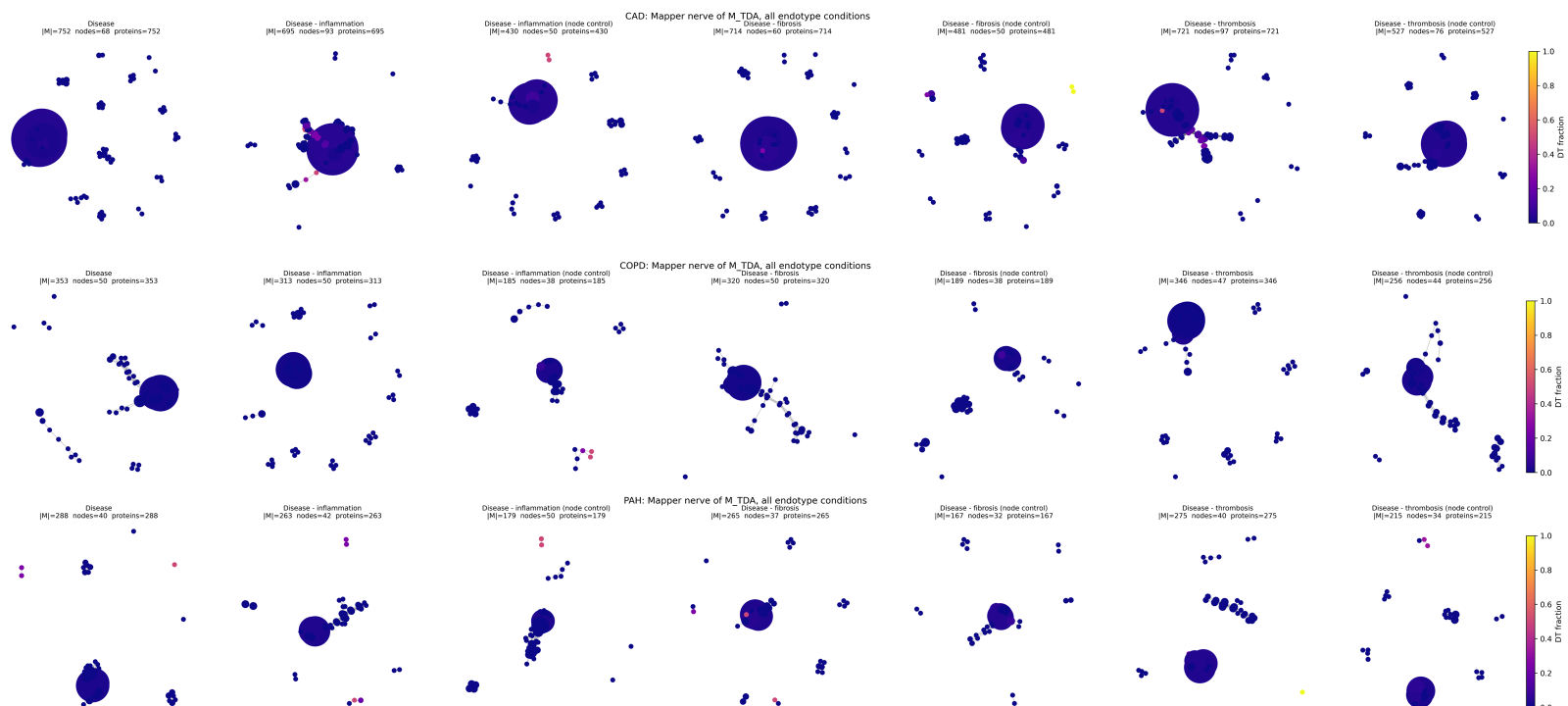

**Fig. S3.** Effect of fibrosis and thrombosis endotype protein removal on Mapper representations. Endotype proteins were removed from the disease seed protein sets for CAD, COPD, and PAH and compared with degree-preserving random control removal. Drug-target fraction is shown in the corresponding heat maps.

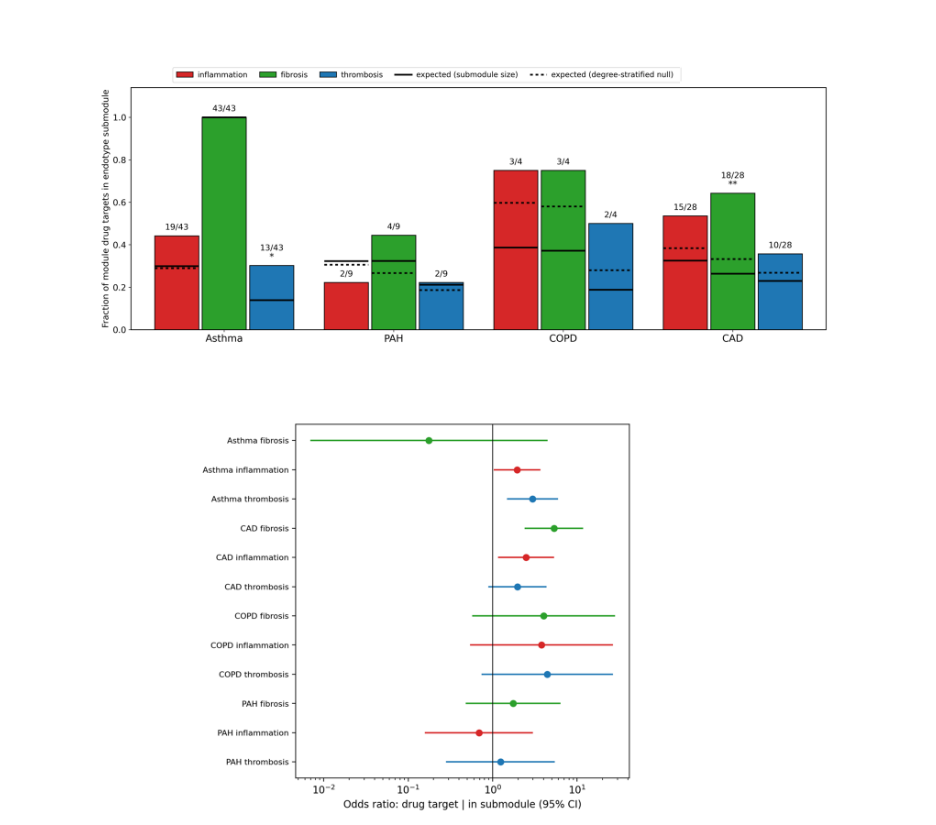

**Fig. S4.** Drug targets and endotypes. (*A*) Drug-target share by endotype submodule for each disease, compared with that expected for submodule size under random assignment and with a degree-stratified null. (*B*) Drug-target enrichment by endotype submodule for each disease, expressed as an odds ratio.

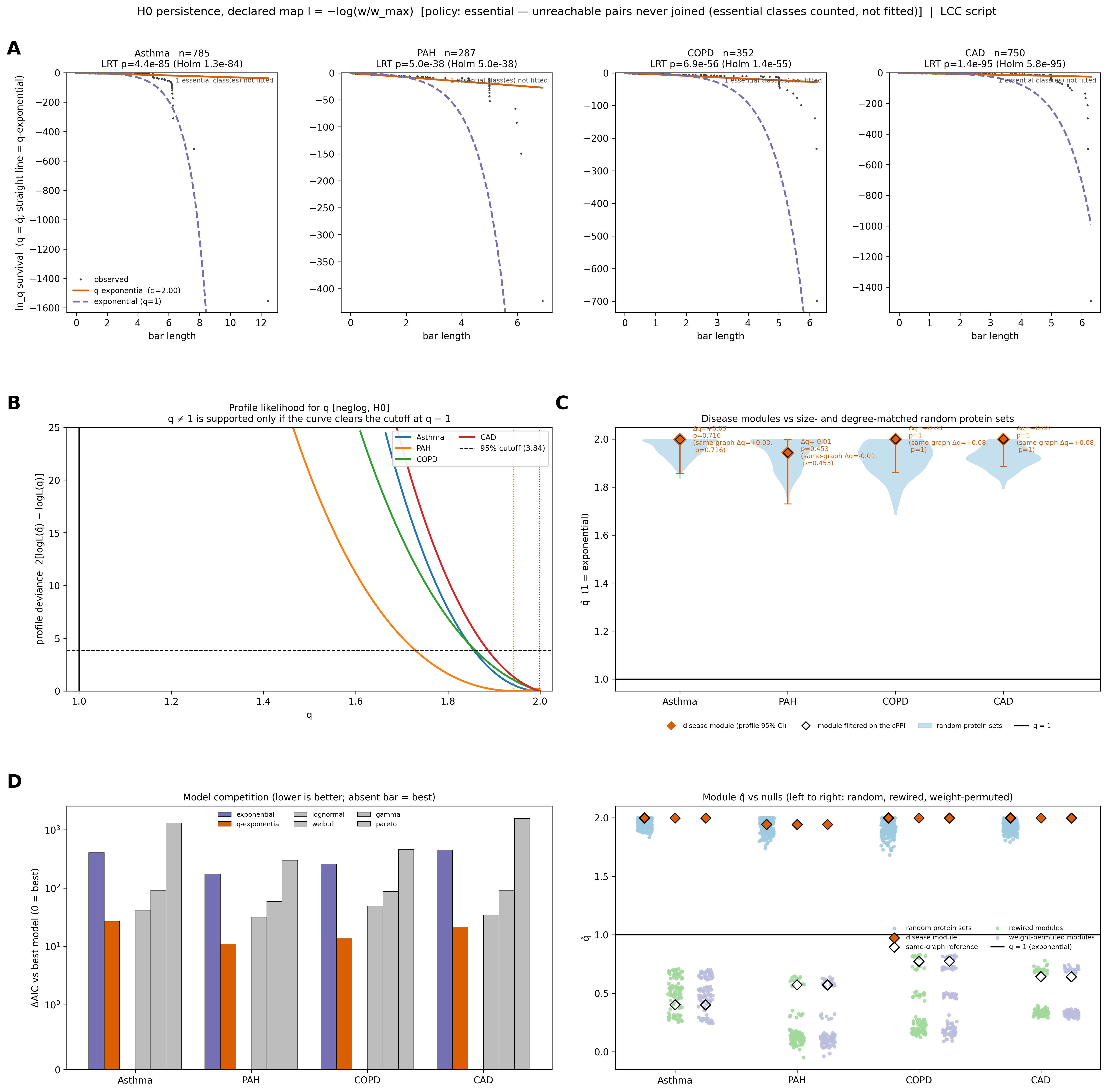

**Fig. S5.** H_0_ persistence in the *HLA*-derived disease modules. (*A*) Survival of H_0_ bar lengths on *q*-logarithmic axes (declared mapping *l* = −log(*w*/*w*_max_)), on which a *q*-exponential is a straight line; points, observed bars; orange, *q*-exponential fit; dashed purple, exponential (*q* = 1). Panel titles give bar counts and likelihood ratio test (LRT) *P* (Holm-adjusted in parentheses). (*B*) Profile likelihood for *q*. A module supports *q* ≠ 1 only if its curve lies above the 95% cutoff (dashed, χ^2^_1_ = 3.84) at *q* = 1 (solid vertical line); dotted lines mark *q̂*. (*C*) *q̂* for each disease module (diamonds, profile 95% CI) against size- and degree-matched random protein sets (violins, 200 per disease); Δ*q*, module minus random median; *P*, empirical lower tail. (*D*) Model competition and within-module nulls. (Left) ΔAIC relative to the best of six families (log scale; an absent bar marks the best model). (Right) *q̂* of each module (diamonds) against, left to right within each disease, random protein sets, rewired modules, and weight-permuted modules.

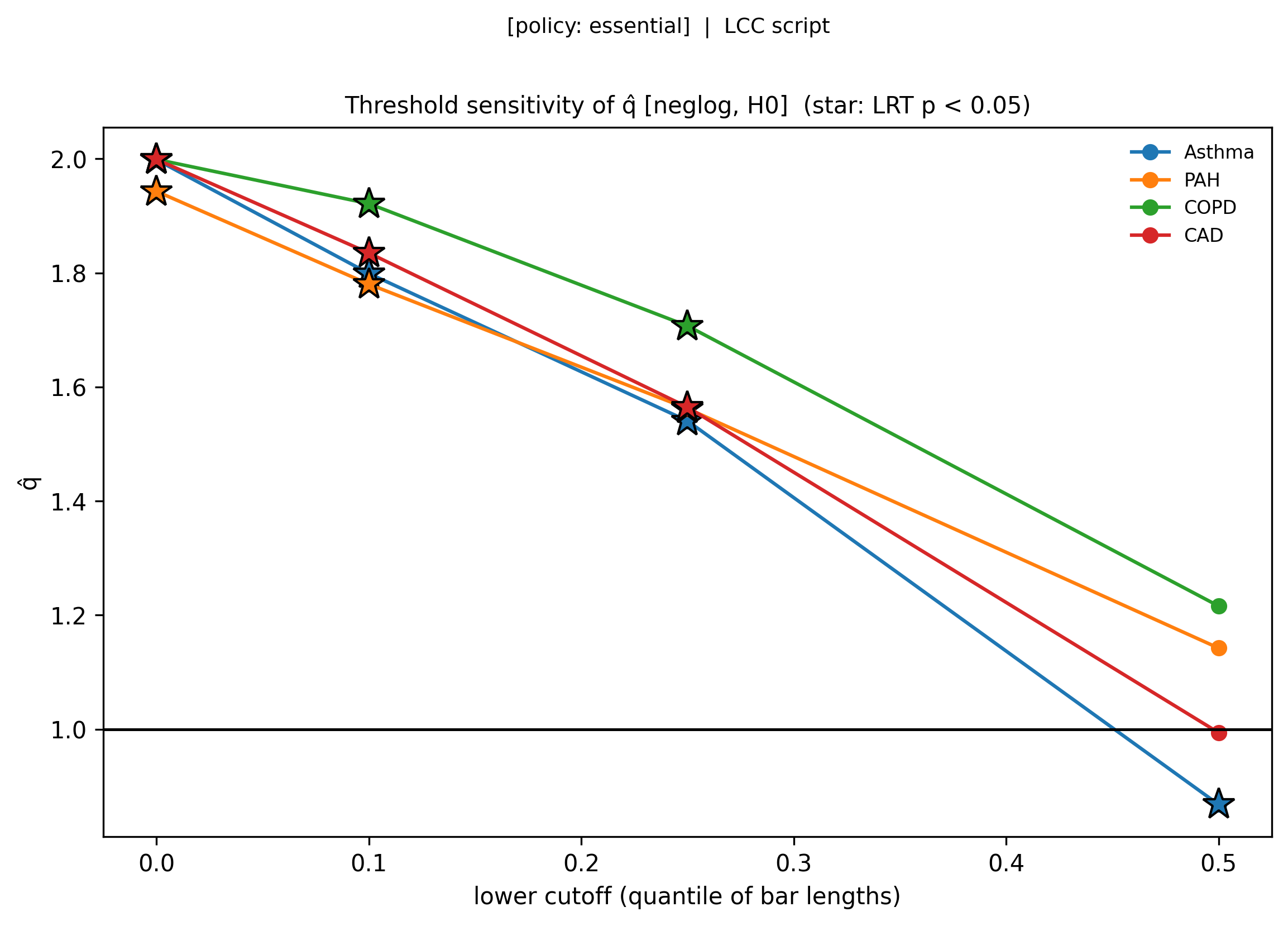

**Fig. S6.** Threshold sensitivity of *H_0_* *q̂* in the *HLA*-derived modules (declared map *l* = −log(*w*/*w*_max_)). *q̂* after excluding bars below the stated quantile of bar length; stars, LRT *P* < 0.05; horizontal line, *q* = 1.

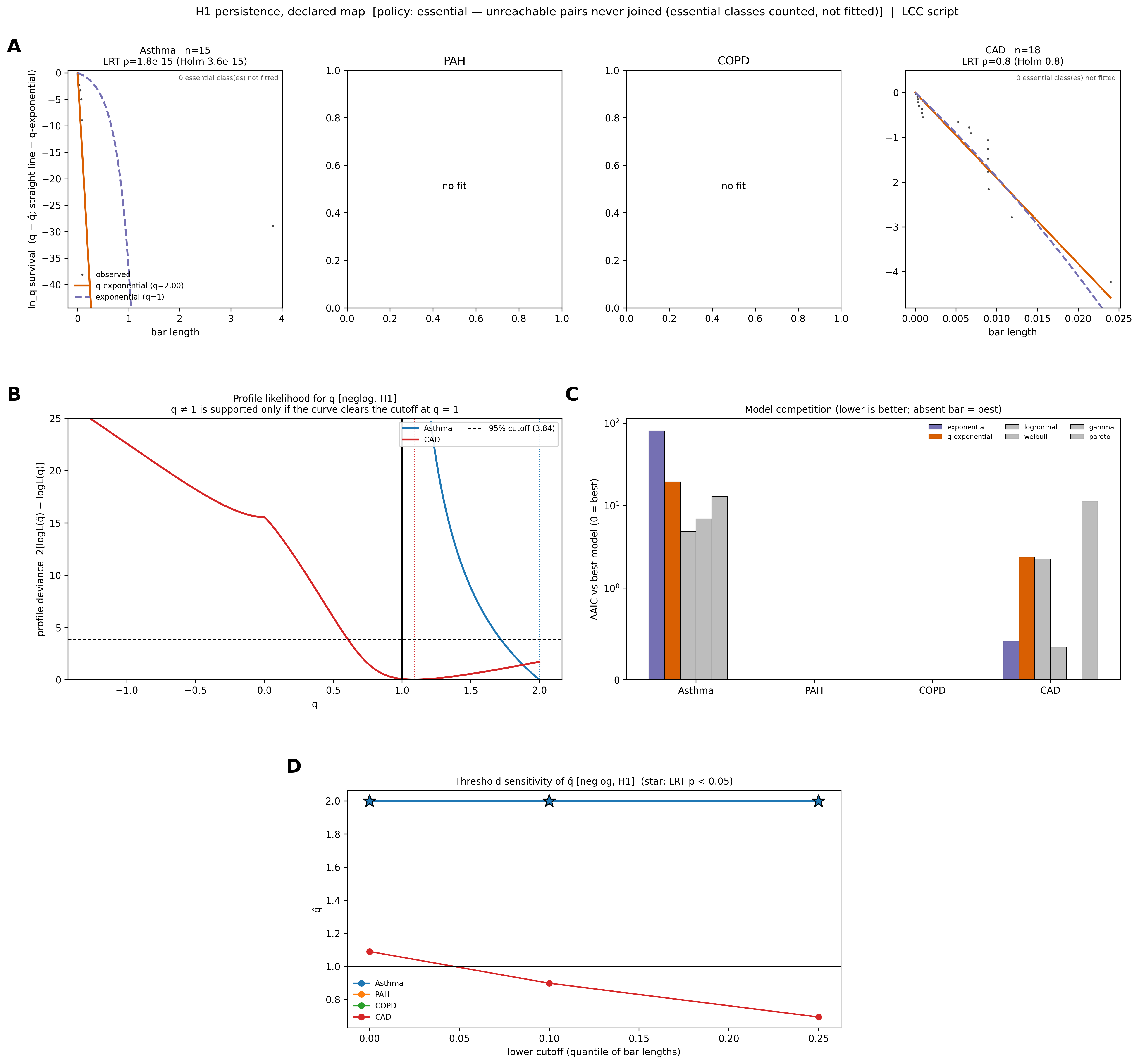

**Fig. S7.** *H_1_* persistence in the *HLA*-derived disease modules (declared map). (*A*) Survival of *H_1_* bar lengths on *q*-logarithmic axes; points, observed bars; orange, *q*-exponential; dashed purple, exponential. (*B*) Profile likelihood for *q*; dashed line, 95% cutoff (3.84); dotted lines, *q̂* (the COPD estimate, *q̂* ≈ −1.4, lies outside the plotted curves). (*C*) Model competition by AIC (log scale; an absent bar marks the best model); null ensembles were not computed for *H_1_* in this analysis. (*D*) Threshold sensitivity of *q̂*; stars, LRT *P* < 0.05. The COPD fit is degenerate.

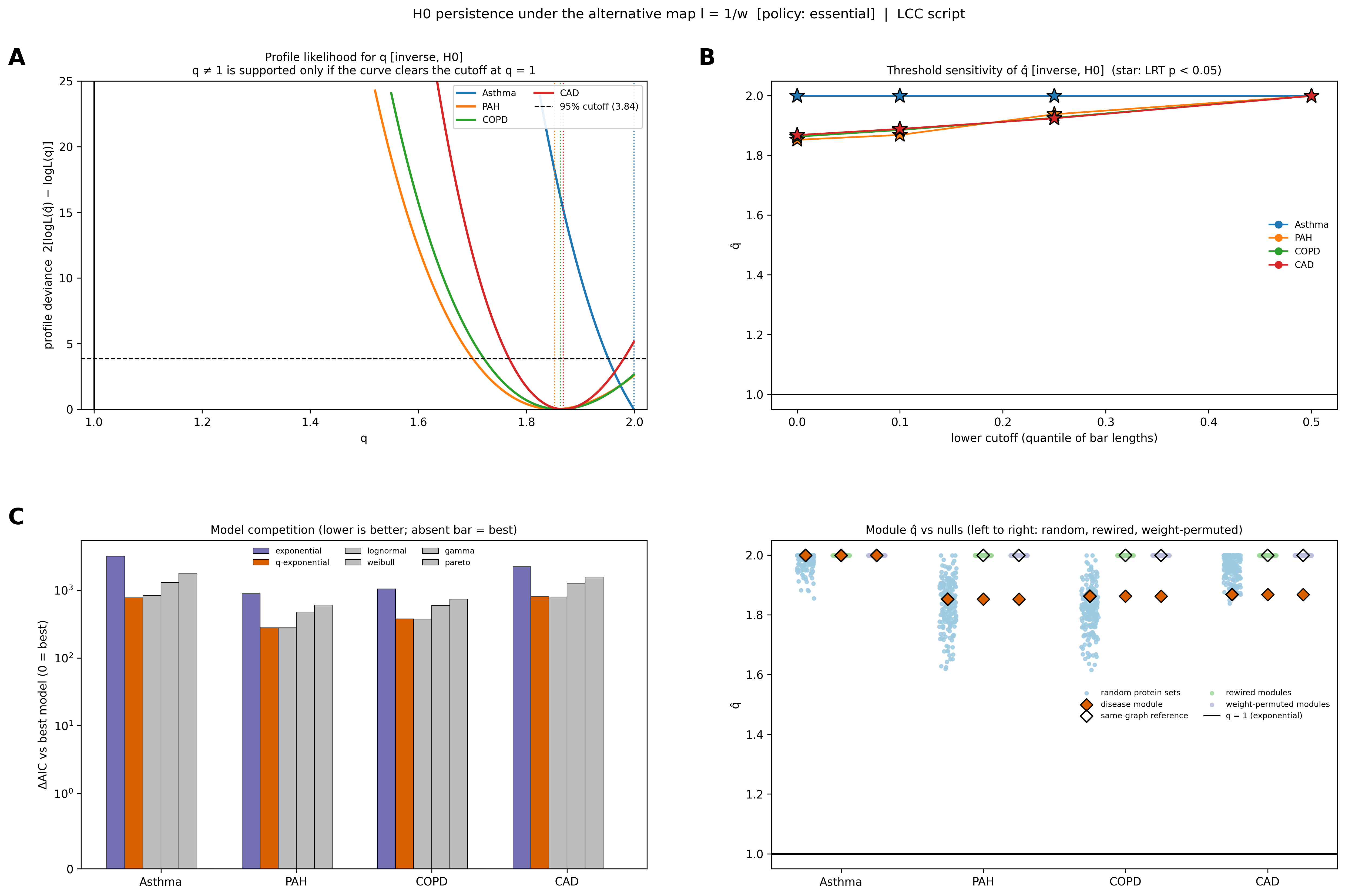

**Fig. S8.** *H_0_* persistence in the HLA-derived disease modules under the alternative map *l* = 1/*w*. (*A*) Profile likelihood for *q*. (*B*) Threshold sensitivity of *q̂*; stars, LRT *P* < 0.05. (*C*) (Left) Model competition by AIC. (Right) *q̂* of each module (diamonds) against random protein sets, rewired modules, and weight-permuted modules; the observed estimate coincides with both within-module nulls and overlaps the random-module ensemble.

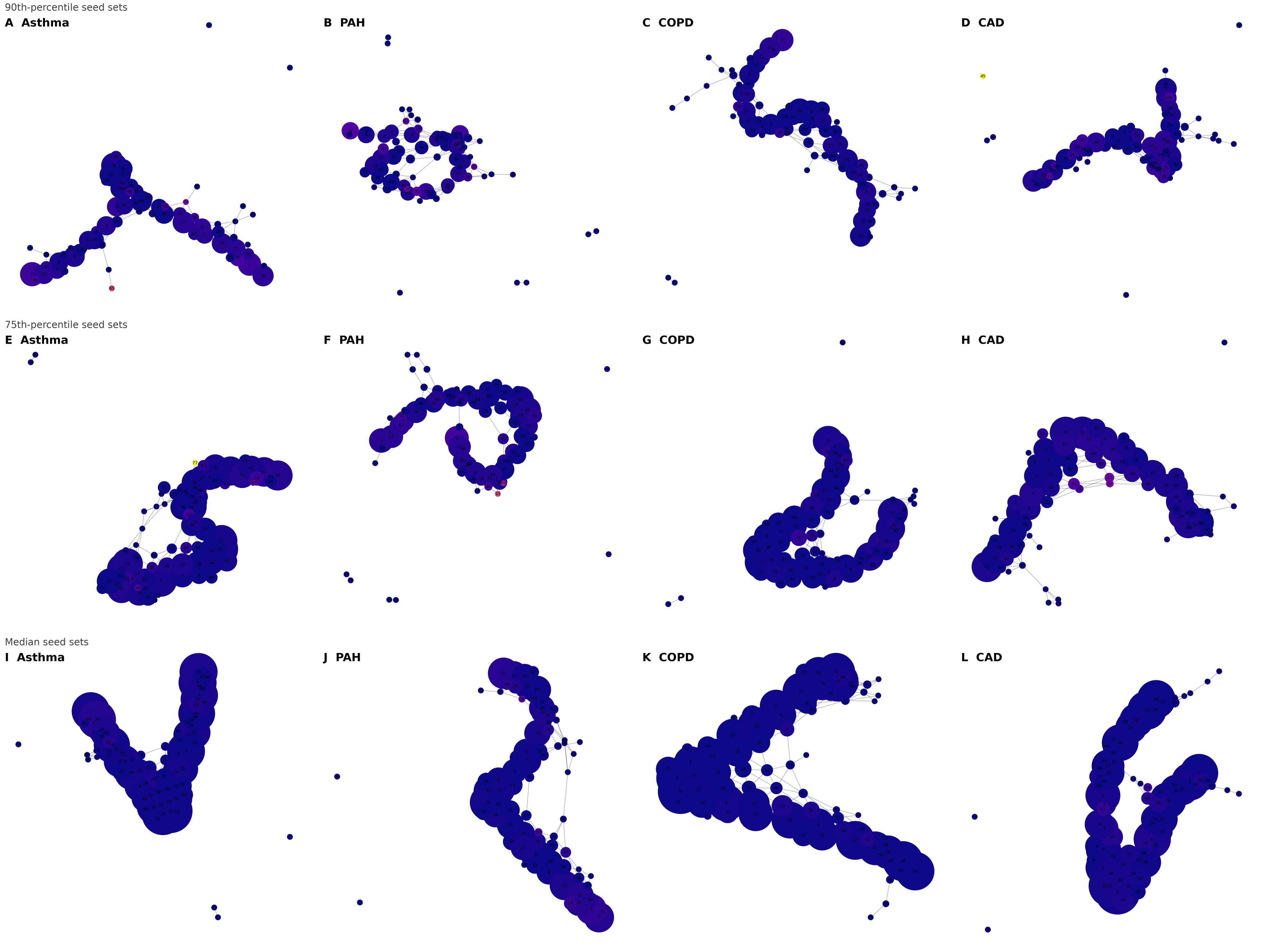

**Fig. S9.** Mapper nerves of the *ELI*-derived disease modules. (*A*–*D*) 90th-percentile, (*E*–*H*) 75th-percentile, and (*I*–*L*) median seed sets, under the single declared setting (two-dimensional lens of first MDS coordinate and *k*NN density; rank-based equal-count cover, 10 cells per axis; one average-linkage cluster per cell), tuned on the 75th-percentile sets and applied unchanged to the other two. Node size is proportional to the number of assigned proteins; color indicates drug-target fraction (dark blue, 0; yellow, 1). No node holds more than 8.5% of module proteins at any cutoff.

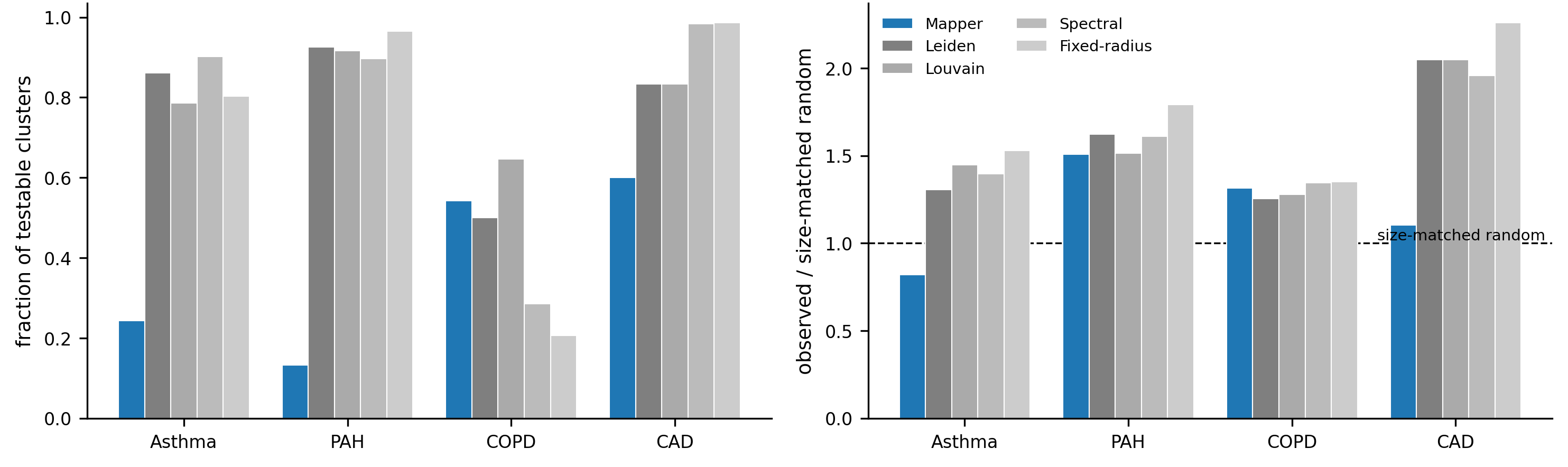

**Fig. S10.** Mapper versus conventional community-detection methods at matched cluster size and coverage. (*A*) Enriched-cluster fraction and (*B*) within-cluster functional relatedness for asthma, PAH, COPD, and CAD proteins.

Supplementary Tables

**Table S1.** Classification of drug-target status (*OTS*-based) by *TDA*-based and *LCC*-based approaches in the conventional analysis

| Method | TP | TN | FP | FN | Sensitivity | Specificity | PPV | NPV | Accuracy |
| --- | --- | --- | --- | --- | --- | --- | --- | --- | --- |
| *TDA*-based | 82 | 81 | 59 | 16 | 0.837 | 0.579 | 0.582 | 0.835 | 0.685 |
| *LCC*-based | 59 | 58 | 60 | 61 | 0.492 | 0.492 | 0.496 | 0.487 | 0.492 |

TP, true positive; TN, true negative; FP, false positive; FN, false negative; PPV, positive predictive value; NPV, negative predictive value.

**Table S2.** Failed-trial drug targets in asthma, PAH, COPD, and CAD: inclusion in the *LCC* versus the Mapper nerve nodes

| Disease | Protein | In *LCC* | Role in *LCC* | In Mapper | Mapper nodes |
| --- | --- | --- | --- | --- | --- |
| Asthma | PTGDR2 | 0 | — | 1 | 15; 49 |
| Asthma | IL13 | 1 | Seed | 1 | 2; 6 |
| Asthma | CXCR2 | 1 | Seed | 1 | 0; 2 |
| Asthma | IL17RA | 1 | Seed | 1 | 2; 5; 6; 9 |
| Asthma | TSLP | 1 | Seed | 1 | 0; 2 |
| Asthma | TNFRSF1A | 1 | Seed | 0 | — |
| Asthma | IL4RA | 1 | Seed | 1 | 10; 14; 24; 26; 30; 32; 36; 38; 76 |
| Asthma | IL9 | 1 | Seed | 1 | 8; 10; 12; 14; 18; 22; 74; 76 |
| Asthma | IL33R | 0 | — | 0 | — |
| PAH | PDGFRA | 1 | Seed | 1 | 55; 56; 58 |
| PAH | KIT | 1 | Connector | 0 | — |
| PAH | NFE2L2 | 1 | Connector | 0 | — |
| PAH | RHOA | 1 | Seed | 1 | 2; 14; 17; 18; 21; 23; 31; 34; 38 |
| PAH | ROCK2 | 1 | Seed | 1 | 12; 15; 17; 19; 21; 22 |
| PAH | ACE2 | 0 | — | 0 | — |
| PAH | ETAR | 1 | Seed | 0 | — |
| PAH | TPH1 | 1 | Seed | 0 | — |
| PAH | ASK1 | 1 | Connector | 0 | — |
| PAH | LTA4H | 1 | Connector | 0 | — |
| COPD | IL5RA | 1 | Connector | 0 | — |
| COPD | MAPK14 | 1 | Connector | 0 | — |
| COPD | IL5 | 0 | — | 0 | — |
| COPD | CXCR2 | 1 | Seed | 1 | 2 |
| COPD | ELANE | 1 | Seed | 1 | 0; 2 |
| COPD | IL33 | 1 | Connector | 1 | 0; 4 |
| COPD | HMGCOR | 0 | — | 0 | — |
| CAD | CETP | 1 | Seed | 1 | 50; 56; 62; 76; 77; 78 |
| CAD | PLA2G7 | 0 | — | 0 | — |
| CAD | PLA2G2A | 0 | — | 0 | — |
| CAD | SOAT1 | 1 | Seed | 1 | 6; 8 |

Mapper excluded 9 failed-trial targets retained by the *LCC*, and included 1 target (PTGDR2) not in the *LCC*. Continuity-corrected McNemar χ^2^ = 4.900 (1 df), two-tailed *P* = 0.0269; discordant odds ratio 0.100 (95% CI 0.003 to 0.802). The corresponding comparison for successful-trial targets was not significant.

**Table S3.** Mean-field statistical-mechanical characterization of the four *HLA*-derived disease-module graphs

| Disease | Nodes | DTs | *β** | *C_V_*(*β**) | *F* | *χ*_DT_ | ⟨\|*m*\|⟩ | *ξ* | Shannon *S* |
| --- | --- | --- | --- | --- | --- | --- | --- | --- | --- |
| Asthma | 786 | 43 | 0.949 | 0.354 | −1172.3 | 14.59 | 0.822 | 0.198 | 2.798 |
| PAH | 288 | 9 | 1.213 | 0.364 | −379.8 | 3.99 | 0.822 | 0.197 | 1.954 |
| COPD | 353 | 4 | 0.949 | 0.358 | −500.7 | 1.63 | 0.815 | 0.206 | 2.327 |
| CAD | 752 | 28 | 0.949 | 0.351 | −1126.7 | 7.00 | 0.827 | 0.205 | 3.143 |

Phenomenological model (Text S1.3). *β** and *C_V_* are computed with a mean-field heat capacity that includes the field contribution. *F* is *U* − *T*·*S*_spin_ with the binary spin entropy of the mean-field product measure. *DT* counts are computed with a schema-aware target loader. *χ_DT_*, drug-target susceptibility; ⟨|*m*|⟩, mean absolute magnetization; *ξ*, correlation length. COPD is not interpretable in this analysis (Text S4).

**Table S4.** Protein-level module-detection statistics against four null models

| **Disease** | **Seeds** | **LCC** | **Comp.** | **z LCC (degree)** | **z LCC (strength)** | **z comp. (degree)** | **Q obs** | **Q rewired** | **z Q (rewired)** | **z Q (wt-perm)** |
| --- | --- | --- | --- | --- | --- | --- | --- | --- | --- | --- |
| Asthma | 785 | 771 | 8 | 16.6 | 12.9 | -18.1 | 0.651 | 0.791 | -12.4 | -12.1 |
| PAH | 287 | 282 | 3 | 10.7 | 8.2 | -12.7 | 0.717 | 0.808 | -4.3 | -4.4 |
| COPD | 352 | 330 | 11 | 10.2 | 8.7 | -12.8 | 0.713 | 0.827 | -6.5 | -5.5 |
| CAD | 751 | 738 | 7 | 14.7 | 12.5 | -16.0 | 0.704 | 0.815 | -9.6 | -9.3 |

Seed-set arm; 500 replicates; empirical P = 0.002 (the 500-replicate floor) for every entry shown. Seeds, proteins admitted to the seed set; LCC, size of the largest connected component of the seed-induced cPPI subgraph; Comp., number of components; Q, weighted Louvain modularity. Degree- and strength-matched nulls replace the proteins; rewired and weight-permuted nulls retain them. The module arm reproduces every entry to within 0.5 z and is omitted. Negative z for Q means the module is less modular than its own degree-preserving rewirings; the close agreement between the rewired and weight-permuted columns indicates that the weight arrangement, not the topology, carries the effect.

**Table S5.** Mapper nerve statistics against two graph null models

| **Disease** | **Arm** | **Nerve nodes** | **Nerve LCC** | **Cycle rank** | **Nerve Q** | **Mean mult.** |
| --- | --- | --- | --- | --- | --- | --- |
| Asthma | Seed set | 61 / -2.06 / -2.50 | 22 / -2.40 / -2.22 | 67 / -1.78 / -1.36 | 0.744 / +2.46 / +1.82 | 2.38 / -2.48 / -1.85 |
| Asthma | Module M | 75 / -0.57 / +1.75 | 21 / -2.35 / -1.54 | 102 / -1.14 / +1.19 | 0.741 / +1.97 / +2.15 | 2.46 / -1.92 / -0.30 |
| PAH | Seed set | 28 / -3.05 / -2.39 | 11 / -2.43 / -2.52 | 23 / -2.27 / -2.10 | 0.651 / +2.25 / +2.03 | 2.34 / -2.05 / -2.04 |
| PAH | Module M | 38 / -1.81 / -3.16 | 17 / -2.33 / -2.76 | 68 / -1.33 / -2.04 | 0.550 / +1.00 / +0.75 | 2.72 / -1.08 / -1.87 |
| COPD | Seed set | 49 / -0.79 / -0.76 | 37 / -0.24 / -0.92 | 78 / -0.87 / -0.88 | 0.580 / +0.16 / +1.06 | 2.44 / -1.08 / -0.85 |
| COPD | Module M | 47 / -0.74 / -1.10 | 22 / -1.23 / -2.33 | 61 / -1.03 / -1.20 | 0.656 / +0.96 / +1.58 | 2.35 / -1.47 / -2.33 |
| CAD | Seed set | 64 / -1.30 / -0.94 | 21 / -1.44 / -0.69 | 66 / -1.28 / -0.77 | 0.794 / +1.81 / +0.23 | 2.19 / -1.87 / -1.46 |
| CAD | Module M | 72 / -0.57 / -0.98 | 12 / -2.19 / -2.51 | 67 / -1.17 / -1.31 | 0.840 / +2.91 / +3.88 | 2.23 / -1.83 / -1.80 |

Each cell gives the observed value, then the z-score against 100 degree-preserving rewired replicates, then against 100 weight-permuted replicates. Arm: the seed set, or the selected module M. Mean mult., mean number of nerve nodes containing each covered protein. Rewiring changes the topology and reassigns the weights; weight permutation holds the topology exactly fixed and permutes the weight multiset across the existing edges. Nerve LCC, nerve modularity and mean multiplicity share their sign across all eight disease-arm combinations under both nulls; node count and cycle rank do so in seven of eight. 24 of 40 comparisons reach P ≤ 0.05 against rewiring and 23 of 40 against weight permutation, against 8 of 40 for degree-matched random protein sets (not shown). The attainable P floor at 100 replicates is 0.010.
